# Bias-reduced estimation of contemporary effective population size from sparse sibship data

**DOI:** 10.64898/2026.12.01.770665

**Authors:** Tetsuya Akita

## Abstract

Estimating contemporary effective population size from offspring sibship frequencies is challenging in large populations, where few or no sibling pairs may be detected. Conventional estimators based on reciprocal sibship frequencies can be highly variable or infinite under such sparse observations. Here, we develop a bias-reduced estimator of parental effective size that combines half-sibling and full-sibling information from both sexes. By applying a Chapman-type correction and Rao–Blackwellization, the proposed estimator remains finite even when no sibling pairs are observed. Under an independent-pair model, we derive its exact finite-sample expectation and relative bias and construct approximate confidence intervals using a scaled-Poisson approximation to weighted kin counts. Through multinomial and individual-based simulations, we evaluate the effects of expected kin counts, full-sibling contributions, and variation in parental reproductive success. Estimation bias was primarily determined by the expected weighted kin count, while greater full-sibling contributions increased sampling variance and reduced precision. Reproductive skew increased overdispersion in kin counts, although its effects were limited under sparse-kin conditions with large effective sizes. We also examine the effects of kinship misclassification and introduce a correction for known half-sibling false-negative probabilities. The proposed framework provides a statistically grounded approach to effective-size estimation from sparse sibship data, potentially extending the scope of genetic monitoring to large populations that have previously been difficult to assess.

## Introduction

Effective population size is a fundamental parameter in population genetics, determining the rate of genetic drift and the loss of genetic variation (Charlesworth, 2009). Contemporary effective size can be characterized at different temporal scales, including effective population size per generation (*N*_e_) and the effective number of breeders per reproductive season (*N*_b_) (Waples, 2025). Estimates of these quantities are increasingly used in conservation and fisheries management, both to assess the maintenance of genetic diversity and evolutionary potential (Hoban et al., 2020; Clarke et al., 2024) and to provide information on the demographic status and dynamics of breeding populations Mamoozadeh et al. (2025); Caballero et al. (2026). Despite its importance for genetic and demographic monitoring, estimating contemporary effective size remains particularly challenging when effective size is large, because the information available from a finite sample becomes insufficient to distinguish among large effective sizes with high precision (Marandel et al., 2019; Waples, 2021; Delord et al., 2025).

Contemporary effective size can be estimated from several features of genomic data, including linkage disequilibrium (LD), close-kin relationships, and temporal changes in allele frequencies. Unlike temporal methods, which require genetic samples collected at two or more time points and may require sampling intervals substantially longer than the generation time in species with overlapping generations, LD-based and sibship-frequency methods can estimate effective size from a single sample (Caballero et al., 2026). Among these approaches, LD-based methods are widely used because they do not require explicit identification of kinship relationships. However, their estimates can become highly uncertain or effectively infinite when sample sizes are small relative to effective size, because the LD signal generated by genetic drift becomes difficult to distinguish from sampling noise (Marandel et al., 2019; Waples, 2021; Delord et al., 2025). Increasing the number of genomic markers improves precision only to a limited extent because genetic information is not fully independent and the number of sampled individuals remains a major constraint (Waples, 2021). An alternative approach is to estimate effective size from sibling relationships among sampled offspring, which provide information on parental reproductive contributions without requiring direct sampling of the parents (Wang, 2009; Waples and Waples, 2011). Unlike LD-based estimates, which can retain signals of genetic drift from earlier generations, sibship-based estimates directly reflect the effective size of the parental population contributing to the sampled offspring. This distinction may be particularly important for demographic monitoring, because sibship-based estimates can respond more directly to changes in the effective number of breeders, whereas LD-based estimates may respond less immediately to abrupt population changes (Santiago et al., 2024; Wang, 2025). However, sibship-based estimation also becomes challenging in populations with large effective sizes, because sibling pairs become increasingly rare in finite offspring samples, limiting the information available for estimation (Waples, 2021; Wang, 2025).

Wang (2009) established a relationship between the frequencies of half-sibling and full-sibling pairs and contemporary effective population size, providing a method-of-moments estimator based on the observed numbers of sibling pairs. Because effective size is estimated from the reciprocal of the observed sibship frequency, the conventional estimator becomes highly variable as the number of detected sibling pairs decreases and is infinite when no sibling pairs are observed. Although sufficiently informative genomic markers can improve the accuracy of kinship classification, they cannot create sibling relationships that are absent from the sample. Previous work addressed a related finite-sample problem by developing a nearly unbiased Chapman-type estimator of effective mother size from maternal half-sibling pairs (Akita, 2020). However, a corresponding estimator that combines half-sibling and full-sibling information from both parental sexes while retaining favorable finite-sample properties has not been established.

Here, we develop a bias-reduced estimator of parental effective size for sparse sibship data by combining a Chapman-type correction with Rao–Blackwellization, a statistical technique that reduces estimator variance through conditional expectation (Casella and Berger, 2002). The proposed estimator incorporates both half-sibling and full-sibling observations and remains finite even when no sibling pairs are detected. We derive its finite-sample expectation and relative bias under an independent-pair model and develop approximate confidence intervals. We then evaluate its performance using multinomial and individual-based simulations, examining the effects of expected kin count, the relative contribution of full-sibling pairs, and reproductive skew, while allowing dependence among pairwise comparisons to arise naturally in the individual-based simulations. Finally, we investigate sensitivity to kinship misclassification and introduce an extension that accounts for a known false-negative probability in half-sibling detection.

## Methods

We use sibship information from sampled offspring to estimate the effective size of the parental population that produced them. Depending on the temporal scope of sampling, the target may correspond to the effective number of breeders, *N*_b_, or contemporary effective population size, *N*_e_; throughout, we use *N*_eff_ as a generic notation for this parental effective size. For readers interested in applying the proposed method to their own data, Table 2 provides point estimates and approximate 95% confidence intervals for representative combinations of observed half-sib and full-sib pair counts.

**TABLE 1.**
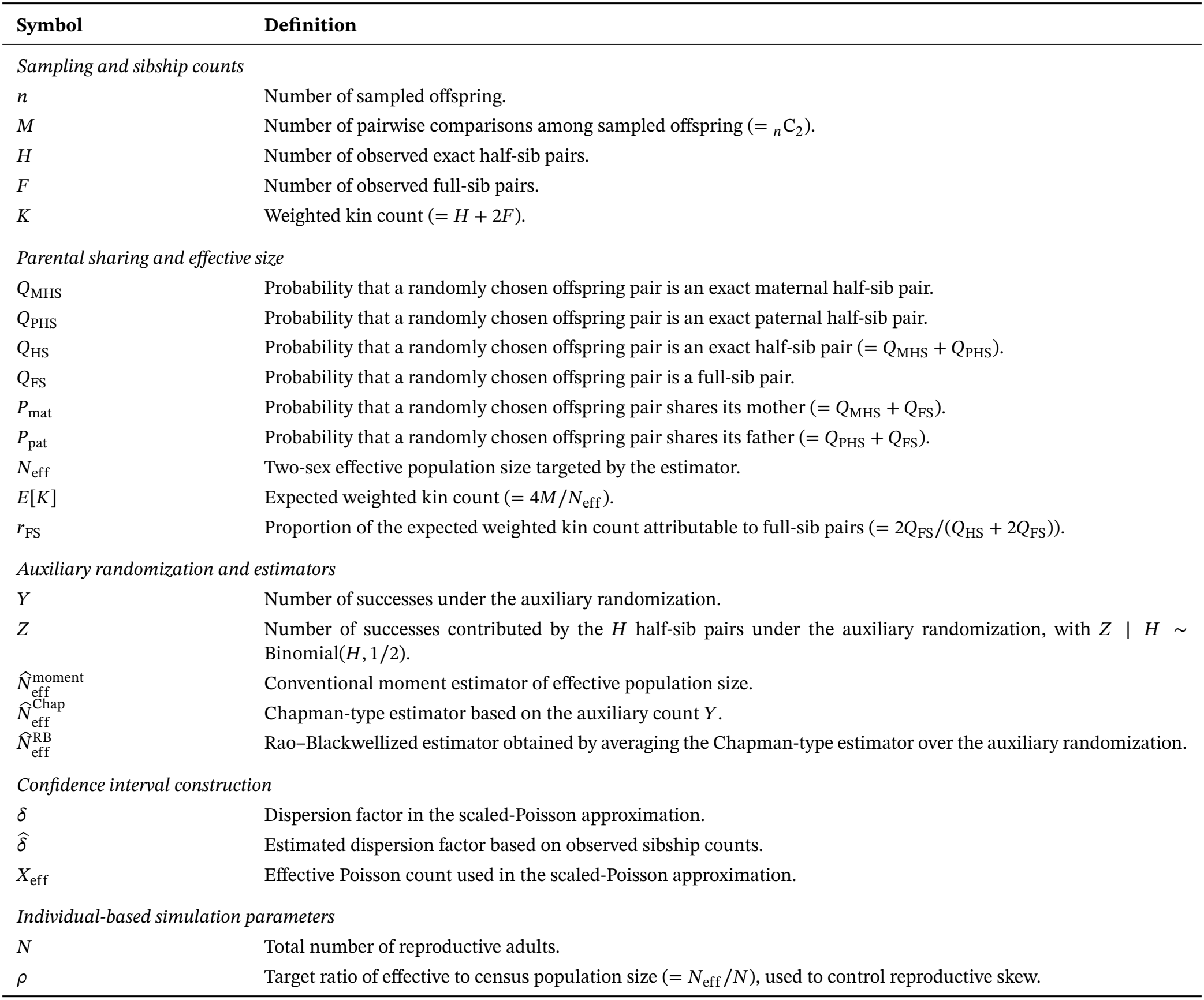
Principal symbols used in the theoretical derivations and simulation analyses.

| **Symbol** | **Definition** |
|---|---|
| *Sampling and sibship counts* |  |
| *n* | Number of sampled offspring. |
| *M* | Number of pairwise comparisons among sampled offspring (= <sub>*n*</sub>C<sub>2</sub>). |
| *H* | Number of observed exact half-sib pairs. |
| *F* | Number of observed full-sib pairs. |
| *K* | Weighted kin count (= *H* + 2*F*). |
| *Parental sharing and effective size* |  |
| *Q*<sub>MHS</sub> | Probability that a randomly chosen offspring pair is an exact maternal half-sib pair. |
| *Q*<sub>PHS</sub> | Probability that a randomly chosen offspring pair is an exact paternal half-sib pair. |
| *Q*<sub>HS</sub> | Probability that a randomly chosen offspring pair is an exact half-sib pair (= *Q*<sub>MHS</sub> + *Q*<sub>PHS</sub>). |
| *Q*<sub>FS</sub> | Probability that a randomly chosen offspring pair is a full-sib pair. |
| *P*<sub>mat</sub> | Probability that a randomly chosen offspring pair shares its mother (= *Q*<sub>MHS</sub> + *Q*<sub>FS</sub>). |
| *P*<sub>pat</sub> | Probability that a randomly chosen offspring pair shares its father (= *Q*<sub>PHS</sub> + *Q*<sub>FS</sub>). |
| *N*<sub>eff</sub> | Two-sex effective population size targeted by the estimator. |
| *E*[*K*] | Expected weighted kin count (= 4*M*/*N*<sub>eff</sub>). |
| *r*<sub>FS</sub> | Proportion of the expected weighted kin count attributable to full-sib pairs (= 2*Q*<sub>FS</sub>/(*Q*<sub>HS</sub> + 2*Q*<sub>FS</sub>)). |
| *Auxiliary randomization and estimators* |  |
| *Y* | Number of successes under the auxiliary randomization. |
| *Z* | Number of successes contributed by the *H* half-sib pairs under the auxiliary randomization, with *Z* \| *H* ∼ Binomial(*H*, 1/2). |
| *N̂*<sub>eff</sub><sup>moment</sup> | Conventional moment estimator of effective population size. |
| *N̂*<sub>eff</sub><sup>Chap</sup> | Chapman-type estimator based on the auxiliary count *Y*. |
| *N̂*<sub>eff</sub><sup>RB</sup> | Rao–Blackwellized estimator obtained by averaging the Chapman-type estimator over the auxiliary randomization. |
| *Confidence interval construction* |  |
| *δ* | Dispersion factor in the scaled-Poisson approximation. |
| *δ̂* | Estimated dispersion factor based on observed sibship counts. |
| *X*<sub>eff</sub> | Effective Poisson count used in the scaled-Poisson approximation. |
| *Individual-based simulation parameters* |  |
| *N* | Total number of reproductive adults. |
| *ρ* | Target ratio of effective to census population size (= *N*<sub>eff</sub>/*N*), used to control reproductive skew. |

**TABLE 2.** Point estimates and approximate 95% confidence limits for representative observed sibship configurations. The conventional moment estimate is given as a multiple of *M*, the Rao–Blackwellized (RB) estimate as a multiple of (*M* + 1), and confidence limits as multiples of *M*, where *M* = _*n*_C_2_. Confidence limits are based on the scaled-Poisson approximation with the observed dispersion estimate 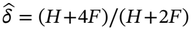 when *K* = *H* + 2*F* > 0; for *K* = 0, *δ* = 2 is used. Numerical coefficients are shown to three decimal places for alignment.

|  |  |  | Point estimate |  | 95% CI |  |
| *H* | *F* | *K* | Moment | RB | Lower | Upper |
|---|---|---|---|---|---|---|
| 0 | 0 | 0 | ∞ | 2.000(*M* + 1) | 0.542*M* | ∞ |
| 1 | 0 | 1 | 4.000*M* | 1.500(*M* + 1) | 0.718*M* | 157.992*M* |
| 2 | 0 | 2 | 2.000*M* | 1.167(*M* + 1) | 0.554*M* | 16.515*M* |
| 3 | 0 | 3 | 1.333*M* | 0.938(*M* + 1) | 0.456*M* | 6.465*M* |
| 4 | 0 | 4 | 1.000*M* | 0.775(*M* + 1) | 0.391*M* | 3.670*M* |
| 5 | 0 | 5 | 0.800*M* | 0.656(*M* + 1) | 0.343*M* | 2.464*M* |
| 6 | 0 | 6 | 0.667*M* | 0.567(*M* + 1) | 0.306*M* | 1.817*M* |
| 7 | 0 | 7 | 0.571*M* | 0.498(*M* + 1) | 0.277*M* | 1.421*M* |
| 8 | 0 | 8 | 0.500*M* | 0.444(*M* + 1) | 0.254*M* | 1.158*M* |
| 9 | 0 | 9 | 0.444*M* | 0.400(*M* + 1) | 0.234*M* | 0.972*M* |
| 10 | 0 | 10 | 0.400*M* | 0.363(*M* + 1) | 0.218*M* | 0.834*M* |
| 0 | 1 | 2 | 2.000*M* | 1.000(*M* + 1) | 0.359*M* | 78.996*M* |
| 1 | 1 | 3 | 1.333*M* | 0.833(*M* + 1) | 0.348*M* | 13.104*M* |
| 2 | 1 | 4 | 1.000*M* | 0.708(*M* + 1) | 0.323*M* | 5.551*M* |
| 3 | 1 | 5 | 0.800*M* | 0.613(*M* + 1) | 0.297*M* | 3.251*M* |
| 4 | 1 | 6 | 0.667*M* | 0.537(*M* + 1) | 0.274*M* | 2.222*M* |
| 5 | 1 | 7 | 0.571*M* | 0.478(*M* + 1) | 0.253*M* | 1.659*M* |
| 6 | 1 | 8 | 0.500*M* | 0.429(*M* + 1) | 0.235*M* | 1.310*M* |
| 7 | 1 | 9 | 0.444*M* | 0.389(*M* + 1) | 0.219*M* | 1.075*M* |
| 8 | 1 | 10 | 0.400*M* | 0.356(*M* + 1) | 0.206*M* | 0.908*M* |
| 9 | 1 | 11 | 0.364*M* | 0.327(*M* + 1) | 0.194*M* | 0.783*M* |
| 10 | 1 | 12 | 0.333*M* | 0.303(*M* + 1) | 0.183*M* | 0.687*M* |
| 0 | 2 | 4 | 1.000*M* | 0.667(*M* + 1) | 0.277*M* | 8.257*M* |
| 1 | 2 | 5 | 0.800*M* | 0.583(*M* + 1) | 0.264*M* | 4.231*M* |
| 2 | 2 | 6 | 0.667*M* | 0.517(*M* + 1) | 0.248*M* | 2.689*M* |
| 3 | 2 | 7 | 0.571*M* | 0.462(*M* + 1) | 0.234*M* | 1.920*M* |
| 4 | 2 | 8 | 0.500*M* | 0.418(*M* + 1) | 0.220*M* | 1.472*M* |
| 5 | 2 | 9 | 0.444*M* | 0.381(*M* + 1) | 0.207*M* | 1.183*M* |
| 6 | 2 | 10 | 0.400*M* | 0.349(*M* + 1) | 0.195*M* | 0.984*M* |
| 7 | 2 | 11 | 0.364*M* | 0.322(*M* + 1) | 0.185*M* | 0.839*M* |
| 8 | 2 | 12 | 0.333*M* | 0.299(*M* + 1) | 0.176*M* | 0.729*M* |
| 9 | 2 | 13 | 0.308*M* | 0.279(*M* + 1) | 0.167*M* | 0.643*M* |
| 10 | 2 | 14 | 0.286*M* | 0.261(*M* + 1) | 0.159*M* | 0.575*M* |

We first formulate effective size in terms of maternal and paternal sharing probabilities. We then introduce an auxiliary parental-side randomization and apply a Chapman-type finite-sample correction, extending the one-sex approach of Akita (2020) to a two-sex setting. Rao–Blackwellization over the auxiliary randomization yields the proposed estimator, while a scaled-Poisson approximation provides confidence intervals for sparse kin counts. Detailed derivations are provided in the Supporting Information, and the principal symbols are summarized in Table 1.

### 2.1 Effective size and parental sharing

We consider a diploid, sexually reproducing population with separate sexes. Let *N*_eff,f_ and *N*_eff,m_ denote the effective sizes of females and males, respectively. Let *P*_mat_ and *P*_pat_ denote the probabilities that two offspring share their mother or father. The corresponding sex-specific effective sizes are defined by

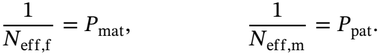

For a diploid population with separate sexes, the inbreeding effective size of the whole population is obtained by combining the female and male effective sizes as (Crow and Denniston, 1988)

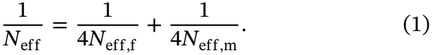

Substituting the parental-sharing probabilities gives

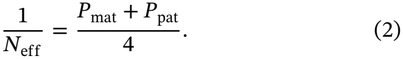

We next express these parental-sharing probabilities in terms of sibship categories. Let *Q*_MHS_, *Q*_PHS_, and *Q*_FS_ denote the probabilities that a pair of offspring are exact maternal half-sibs, exact paternal half-sibs, and full-sibs, respectively, and define *Q*_HS_ = *Q*_MHS_ + *Q*_PHS_. Because maternal half-sibs and full-sibs share a mother, whereas paternal half-sibs and full-sibs share a father,

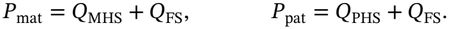

Therefore,

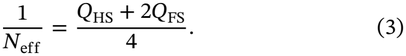

This expression corresponds to the sibship-based relationship of Wang (2009) under the simplified assumption of no departure from Hardy–Weinberg equilibrium. It also makes clear that an exact half-sib pair represents one parental-sharing event, whereas a full-sib pair represents two.

### 2.2 Conventional moment estimator

Suppose that *n* offspring are sampled, yielding *M* = _*n*_C_2_ pairwise comparisons. Let *H* and *F* denote the observed numbers of exact half-sib and full-sib pairs, respectively. Replacing the relationship probabilities in Eq. 3 by their corresponding sample frequencies gives the conventional moment estimator

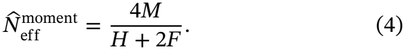

Define the weighted kin count as

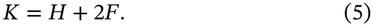

Equation 4 can then be written as

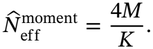

The weighting in *K* follows directly from the parental-sharing formulation above: an exact half-sib pair represents one shared parent, whereas a full-sib pair represents two shared parents. Accordingly, *K*/(4*M*) provides a natural moment estimator of 1/*N*_eff_.

The difficulty arises when this estimator is inverted to estimate *N*_eff_ . Because the reciprocal transformation is nonlinear, sampling variation in a small kin count produces an asymmetric sampling distribution and substantial finite-sample bias. Moreover, when *K* = 0, the conventional estimator is infinite. These problems become particularly important when the parental effective size is large relative to the number of sampled offspring, such that the expected number of observed kin pairs is small. A related inverse-count problem was demonstrated for a one-sex half-sib estimator by Akita (2020).

The conventional moment estimator is equivalent to the sibship-frequency estimator used by Wang (2025) under random mating. Although Wang (2025) recognized that sparse sibship observations can produce infinite estimates, estimation performance was evaluated primarily on the reciprocal effective-size scale, using the harmonic mean of estimated effective sizes and the bias and root mean squared error of their reciprocals. On this scale, the conventional estimator is unbiased because 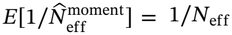. In contrast, our focus is on estimating *N*_eff_ itself, for which the conventional estimator is infinite when *K* = 0 and suffers from inverse-count bias when *K* > 0.

### 2.3 Bias-reduced estimation by Chapman correction and Rao–Blackwellization

To reduce the finite-sample bias of the conventional moment estimator, we introduce an auxiliary randomization that converts the observed sibship configuration into a binomial counting problem. For each offspring pair, either the maternal or paternal side is selected with equal probability. A success is recorded if the selected parent is shared by the pair. Under this construction, an unrelated pair contributes no success, an exact half-sib pair contributes a success with probability 1/2, and a full-sib pair always contributes a success.

Let *Y* denote the total number of successes among the *M* pairwise comparisons. The success probability for a randomly chosen pair is

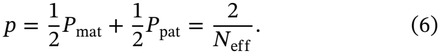

Under the pairwise-independence model, *Y* ∼ Binomial(*M, p*). Applying a Chapman-type correction to the reciprocal of this binomial count (Chapman, 1951) gives

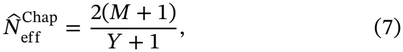

which is analogous to the Chapman-type estimator of effective mother size developed by Akita (2020).

The auxiliary randomization is used only for the derivation; the realized value of *Y* is not observed. Each full-sib pair contributes one success, whereas each exact half-sib pair contributes a Bernoulli success with probability 1/2. Thus,

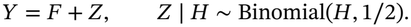

Taking the conditional expectation of Eq. 7 given *H* and *F* eliminates the auxiliary randomization through Rao–Blackwellization (Casella and Berger, 2002), yielding

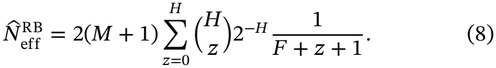

The full derivation, including the finite-sample expectation of the Chapman-type estimator and the Rao–Blackwellization step, is given in Appendix S1.

When no full-sib pairs are observed (*F* = 0), a situation expected to be common in sparse-kin datasets, Eq. 8 simplifies to

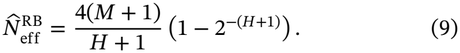

The derivation of this half-sib-only form is given in Appendix S1.3. Unlike the conventional moment estimator, Eq. 9 remains finite when no half-sib pairs are observed; for example, *H* = 0 gives 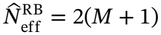.

Illustrative estimates and approximate 95% confidence intervals for sparse sibship configurations are presented in Table 2 (see the following subsection for the confidence interval construction). The Rao–Blackwellized estimator remains finite when no kin pairs are observed (*K* = 0) and generally gives smaller estimates than the conventional moment estimator for the configurations considered. Although the difference between the estimators tends to decrease as the number of observed kin pairs increases, the confidence intervals remain wide when only a few kin pairs are detected.

The Rao–Blackwellized estimator also depends on the separate values of *H* and *F*, rather than only on their weighted sum *K* = *H* + 2*F*. This occurs because full-sib pairs contribute deterministically to the auxiliary count *Y*, whereas half-sib pairs contribute stochastically. Consequently, configurations with the same *K* can yield different Rao–Blackwellized estimates and confidence intervals, as illustrated by the configurations (*H, F*) = (2, 0) and (0, 1) in Table 2. A formal demonstration of why the Rao–Blackwellized estimator cannot generally be expressed as a function of *K* alone is provided in Appendix S1.4.

The numerical differences between the estimators do not establish which is closer to the true *N*_eff_ . We therefore compare their finite-sample bias and accuracy through simulation. The confidence intervals presented in Table 2 are based on the scaled-Poisson approximation developed in the following subsection, which accounts for the different contributions of half-sib and full-sib pairs to the variance of the weighted kin count.

### 2.4 Confidence intervals for sparse kin counts

Point estimates alone can be misleading when only a few kin pairs are observed, because uncertainty in parental-sharing probabilities is substantial. We therefore construct approximate 95% confidence intervals for *N*_eff_ using a scaled-Poisson approximation to the weighted kin count *K* (Bohm and Zech, 2010). This approximation accounts for the greater contribution of full-sib pairs to the sampling variance through a dispersion factor *δ* (1 ≤ *δ* ≤ 2; Appendix S2.1).

For *K* > 0, the dispersion factor and the corresponding effective Poisson count are estimated from the observed sibship counts as

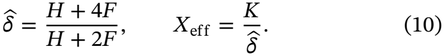

An approximate 95% confidence interval for *N*_eff_ is then obtained as

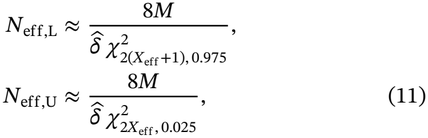

where 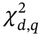 is the *q* quantile of a chi-square distribution with *d* degrees of freedom. These limits are approximate because the effective Poisson count may be non-integer and the dispersion factor is estimated from the observed data (Appendix S2.2).

When no kin pairs are observed (*K* = 0), the dispersion factor cannot be estimated. Using its upper bound *δ* = 2, we obtain the approximate interval

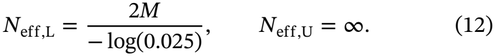

Thus, zero observed kin pairs provide a finite lower confidence bound but no finite upper bound on *N*_eff_ (Appendix S2.3). The coverage properties of the proposed intervals are evaluated through simulation.

### 2.5 Theoretical biases under independent pair comparisons

We characterized the finite-sample biases of both estimators under a model in which offspring-pair comparisons are independent and share common probabilities of being classified as exact half-sibs, full-sibs, or unrelated pairs.

For the RB estimator, the unconditional relative bias is

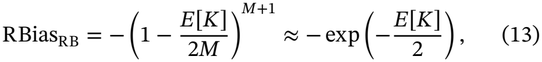

where *E*[*K*] = 4*M*/*N*_eff_ . Thus, the RB estimator has negative bias that decreases in magnitude as the expected weighted kin count increases. Unlike the point estimate, which depends separately on *H* and *F*, its theoretical relative bias depends only on *E*[*K*] and *M*, irrespective of the relative contributions of half-sib and full-sib pairs (Appendix S1.2).

For the conventional moment estimator, the unconditional expectation is infinite whenever *P*(*K* = 0) > 0. We therefore evaluated its relative bias conditional on observing at least one kin pair:

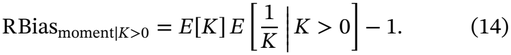

Under the same model, this conditional expectation can be evaluated directly from the probability distribution of *K*, without Monte Carlo approximation (Appendix S3).

### 2.6 Simulation study

We evaluated the finite-sample performance of the proposed estimator and confidence intervals using three simulation frameworks: a multinomial pair model, an individual-based reproductive model, and a model incorporating kinship misclassification. The primary estimator comparison used sibship probabilities consistent with independent maternal and paternal assignments, while additional simulations assessed sensitivity to sibship composition, reproductive skew, and kinship misclassification, with detailed results provided in the Supporting Information.

#### 2.6.1 Multinomial pair model

We parameterized the sibship probabilities using the effective size *N*_eff_ and the proportion of the expected weighted kin count attributable to full-sib pairs,

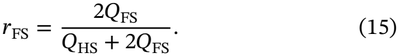

For the primary comparison between the conventional moment and Rao–Blackwellized estimators, we specified sibship probabilities consistent with independent maternal and paternal assignments and equal parental-sharing probabilities between sexes. Under these assumptions,

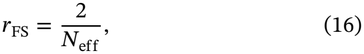

which determines the full-sib contribution from the effective size alone. We additionally examined a wider range of *r*_FS_ values without imposing this relationship to assess sensitivity to the relative contributions of half-sib and full-sib pairs (Appendix S4.1).

We fixed *n* = 200 (*M* = 19,900) and varied the expected weighted kin count, *E*[*K*] = 4*M*/*N*_eff_ , over 0.5, 1, 2, 3, 5, 8, 12, and 20. We generated 100,000 replicate datasets for each of the eight primary scenarios. Additional simulation settings and results of the full-sib contribution sensitivity analysis are provided in Appendix S4.1.

#### 2.6.2 Individual-based reproductive model

The multinomial pair model assumes independence among offspring-pair comparisons, whereas comparisons sharing offspring may be dependent because of the underlying family structure. To examine the consequences of this dependence, we conducted individual-based simulations in which offspring were assigned maternal and paternal identities drawn from populations of reproductive adults.

We assumed equal numbers of female and male parents and modeled variation in parental reproductive contributions using gamma-distributed reproductive weights. Reproductive skew was controlled by varying the target ratio *ρ* = *N*_eff_ /*N*, where *N* is the number of reproductive adults, across six values (1, 0.2, 0.05, 0.02, 0.01, and 0.005). Parental identities were simulated using an equivalent Dirichlet–multinomial formulation. The reference effective size was defined from the marginal maternal and paternal sharing probabilities, averaged over parental reproductive weights, rather than from the realized parental contributions in each replicate (Appendix S4.2). As in the multinomial simulation, we assumed independent maternal and paternal assignments with equal marginal parental-sharing probabilities between sexes, yielding the same relationship between *r*_FS_ and effective size (Eq. 16).

We considered four offspring sample sizes (*n* = 100, 200, 400, and 800) and four target effective sizes (*N*_eff_ = 4,000, 16,000, 64,000, and 256,000). The nominal expected weighted kin counts for these combinations are summarized in Table 3. In particular, combinations with approximately equal *E*[*K*] were included to examine whether estimation performance depends primarily on the expected kin count or is additionally influenced by the underlying family structure.

**TABLE 3.** Nominal expected weighted kin counts, *E*[*K*] = 4*M*/*N*_eff_ , for combinations of offspring sample size (*n*) and target effective population size (*N*_eff_) used in the individual-based simulations. Bold values indicate combinations with approximately equal expected kin counts (*E*[*K*] ≈ 5).

|  | *N*<sub>eff</sub> |  |  |  |
| *n* | 4,000 | 16,000 | 64,000 | 256,000 |
|---|---|---|---|---|
| 100 | **4.95** | 1.24 | 0.31 | 0.08 |
| 200 | 19.90 | **4.98** | 1.24 | 0.31 |
| 400 | 79.80 | 19.95 | **4.99** | 1.25 |
| 800 | 319.60 | 79.90 | 19.98 | **4.99** |

The simulation comprised 96 parameter combinations, with 10,000 replicate datasets per combination. For each replicate, we calculated both estimators and the proposed confidence intervals from the observed half-sib and full-sib counts. We evaluated relative bias, relative RMSE, confidence interval coverage, and the variance-to-mean ratio of *K*. Additional simulation details and numerical results are provided in Appendix S4.2.

#### 2.6.3 Sensitivity to kinship misclassification

We examined sensitivity to kinship misclassification by considering false-positive assignments of unrelated pairs as half-sibs and false-negative assignments of true half-sib pairs as unrelated. We focused on these two error types because unrelated pairs dominate sparse-kin datasets, making even low false-positive rates potentially consequential. Full-sib classifications were assumed to be error-free to isolate the effects of misclassification between unrelated and half-sib pairs.

Using a representative sparse-count scenario with *E*[*K*] = 5 and *r*_FS_ = 0.1, we introduced false-positive probabilities of 0, 10^−6^, and 10^−5^ per unrelated pair, and false-negative probabilities of 0, 0.1, and 0.2 per true half-sib pair. We first evaluated the RB estimator and its approximate confidence intervals using the misclassified counts without correcting for classification errors. Further details are provided in Appendix S4.3.

We additionally evaluated an extension of the RB estimator that corrects for false-negative assignments when the half-sib detection probability is known. The correction modifies the auxiliary binomial probability in the RB estimator to account for imperfect half-sib detection, while leaving false-positive assignments uncorrected. We compared the relative bias and relative RMSE of the corrected and uncorrected estimators under the same nine misclassification scenarios. The derivation and implementation of the corrected estimator are provided in Appendix S4.4.

#### 2.6.4 Performance measures

Across simulation scenarios, we evaluated the relative bias and relative root mean squared error (RMSE) of the point estimators, together with the empirical coverage of the proposed 95% confidence intervals. Because the conventional moment estimator is infinite when *K* = 0, we recorded the probability of infinite estimates separately and evaluated its bias and RMSE conditional on *K* > 0. In contrast, the Rao–Blackwellized estimator remains finite for all observed sibship configurations and was evaluated unconditionally across all replicates.

We also examined confidence interval coverage conditional on observing no full-sib pairs (*F* = 0), including a separate evaluation excluding zero-kin observations (*H* > 0). These conditional summaries were used as diagnostics of interval behavior rather than as separate requirements for nominal 95% coverage. Detailed results are provided in Appendix S4.

The assumptions underlying point estimation, bias and RMSE evaluation, confidence interval construction, and the two simulation models are summarized in Table 4.

**TABLE 4.**
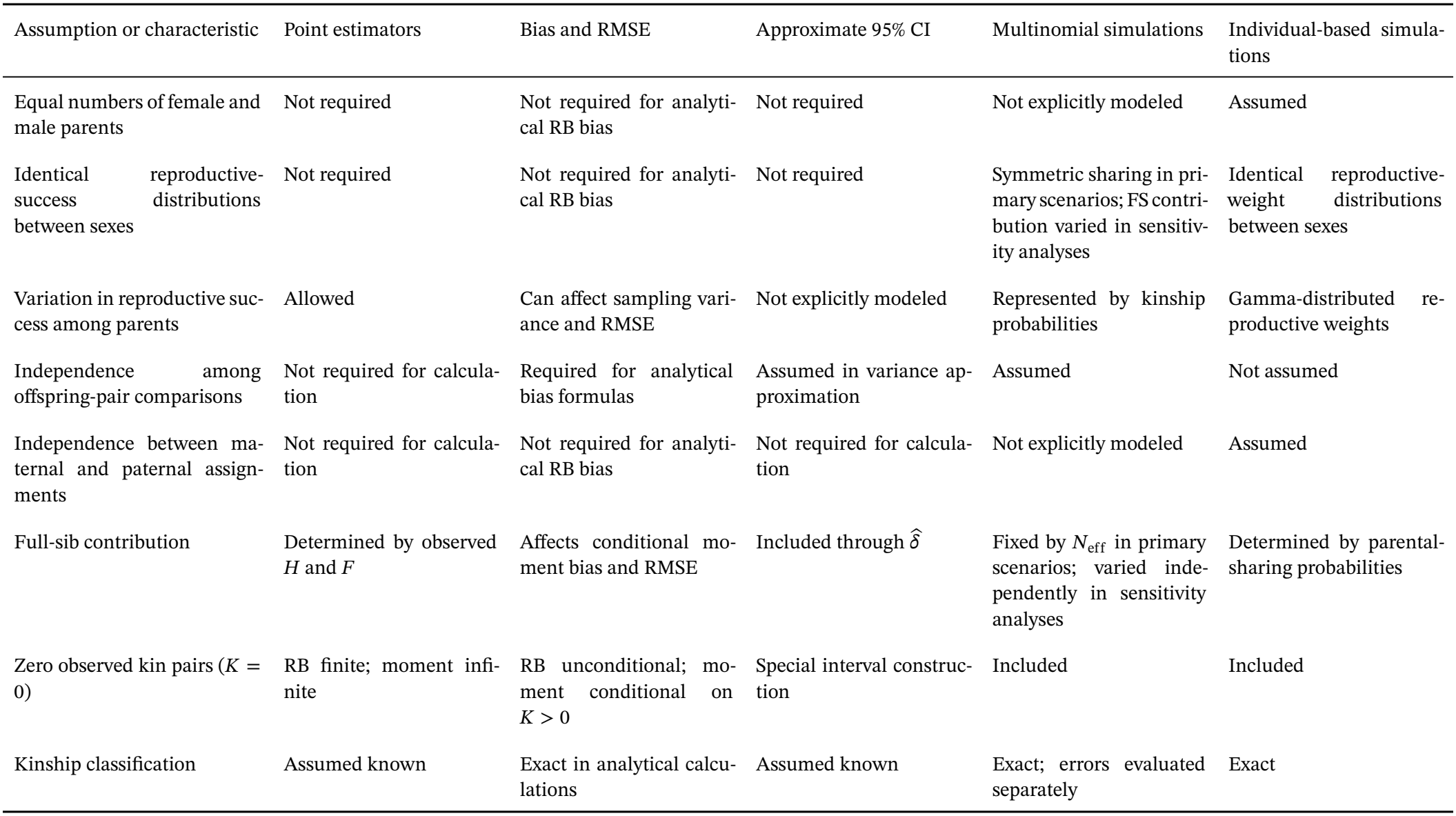
Assumptions and model characteristics associated with point estimation, bias and RMSE evaluation, approximate 95% confidence intervals, and the two simulation models.

### 2.7 Use of generative artificial intelligence

ChatGPT (OpenAI) was used to assist with mathematical derivations, code development, and manuscript preparation. The author critically evaluated and verified the AI-assisted outputs and take full responsibility for the content and conclusions of this study.

## 3 Results

### 3.1 Finite-sample performance under the multinomial pair model

The relative biases of both estimators closely followed their theoretical expectations under the multinomial pair model (Fig. 1A; Appendix S4.1). The Rao–Blackwellized (RB) estimator exhibited negative relative bias that decreased in magnitude as the expected weighted kin count increased. Its relative bias was approximately −78%, −37%, and −8% at *E*[*K*] = 0.5, 2, and 5, respectively, approaching zero at larger expected kin counts. In contrast, the conventional moment estimator, evaluated conditional on *K* > 0, showed negative relative bias at very small expected kin counts but positive bias at intermediate values. Its conditional relative bias reached approximately 30% at *E*[*K*] = 3–5 before declining as *E*[*K*] increased.

**FIGURE 1.**
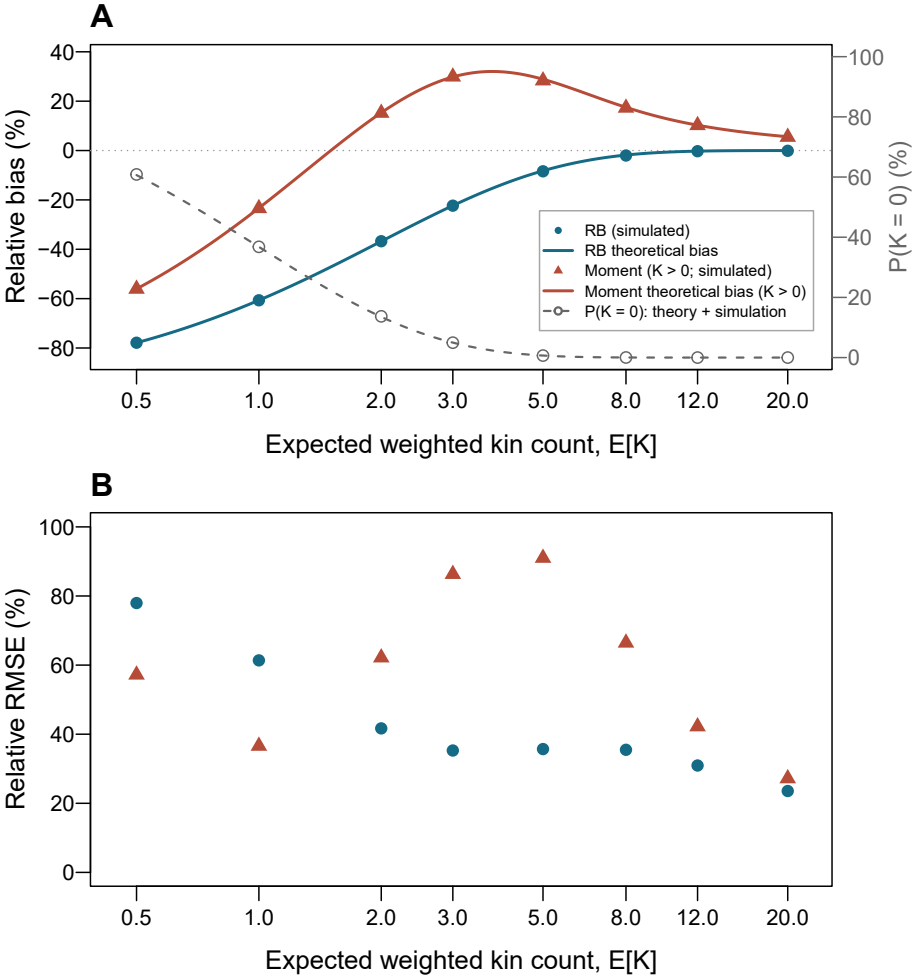
Finite-sample performance of the conventional moment and Rao–Blackwellized (RB) estimators under the multinomial pair model. (A) Relative bias of both estimators, together with their theoretical expectations and the probability of observing no kin pairs, *P*(*K* = 0) (right axis). (B) Relative root mean squared error (RMSE) of both estimators. Simulation results are shown as points, whereas theoretical expectations are shown as curves. The RB estimator was evaluated across all replicates, whereas the moment estimator was evaluated conditional on observing at least one kin pair (*K* > 0), because it yields an infinite estimate when *K* = 0. Sibship probabilities were specified assuming independent maternal and paternal assignments with equal parental-sharing probabilities between sexes. Each scenario comprised 100,000 replicates of *n* = 200 offspring. The horizontal axes are logarithmically scaled.

The apparent performance of the moment estimator at very small expected kin counts must be interpreted in conjunction with the probability of observing no kin pairs (Fig. 1A, right axis). This probability was approximately 61%, 37%, and 14% at *E*[*K*] = 0.5, 1, and 2, respectively. The moment estimator produced infinite estimates in these cases, whereas the RB estimator remained finite. Accordingly, the relative biases of the two estimators describe different sampling distributions: the RB estimator was evaluated across all replicates, whereas the moment estimator was evaluated only when *K* > 0.

The relative root mean squared error (RMSE) showed a corresponding difference between the estimators (Fig. 1B). At extremely small expected kin counts, the conditional RMSE of the moment estimator was lower than the unconditional RMSE of the RB estimator. At intermediate expected kin counts, however, the RB estimator exhibited substantially lower RMSE, consistent with the reduction in inverse-count bias. These comparisons do not represent a common unconditional risk criterion because the moment estimator is infinite when *K* = 0.

The proposed 95% confidence intervals were conservative under the pair-independent multinomial model. In a supplementary sensitivity analysis allowing the full-sib contribution to vary independently of effective size, including scenarios with substantial contributions from full-sib pairs, empirical coverage exceeded the nominal level across all 48 parameter combinations (95.1–99.8%; Appendix S4.1; Table S1).

Although overall confidence interval coverage was conservative across the multinomial scenarios, coverage conditional on observing no full-sib pairs remained above 95% for *E*[*K*] ≤ 5, even when the full-sib contribution was maximal (*r*_FS_ = 1). However, conditional coverage could decline substantially at larger expected kin counts when the underlying full-sib contribution was high (Fig. S1; Table S1).

### 3.2 Performance under reproductive skew and dependent pair comparisons

The individual-based simulations showed that the Rao–Blackwellized (RB) estimator retained similar performance across different levels of reproductive skew and offspring sample sizes under sparse-kin conditions (Fig. 2). We focused on four combinations of sample size and target effective size with approximately equal expected weighted kin counts (*E*[*K*] ≈ 5; Table 3). Across these combinations and six levels of reproductive skew, relative bias ranged from −8.5% to −7.4%, closely matching the theoretical prediction of approximately −8% under independent pair comparisons (Fig. 2A). Relative RMSE also remained similar across conditions, ranging from 35.3% to 37.0% (Table S2).

**FIGURE 2.**
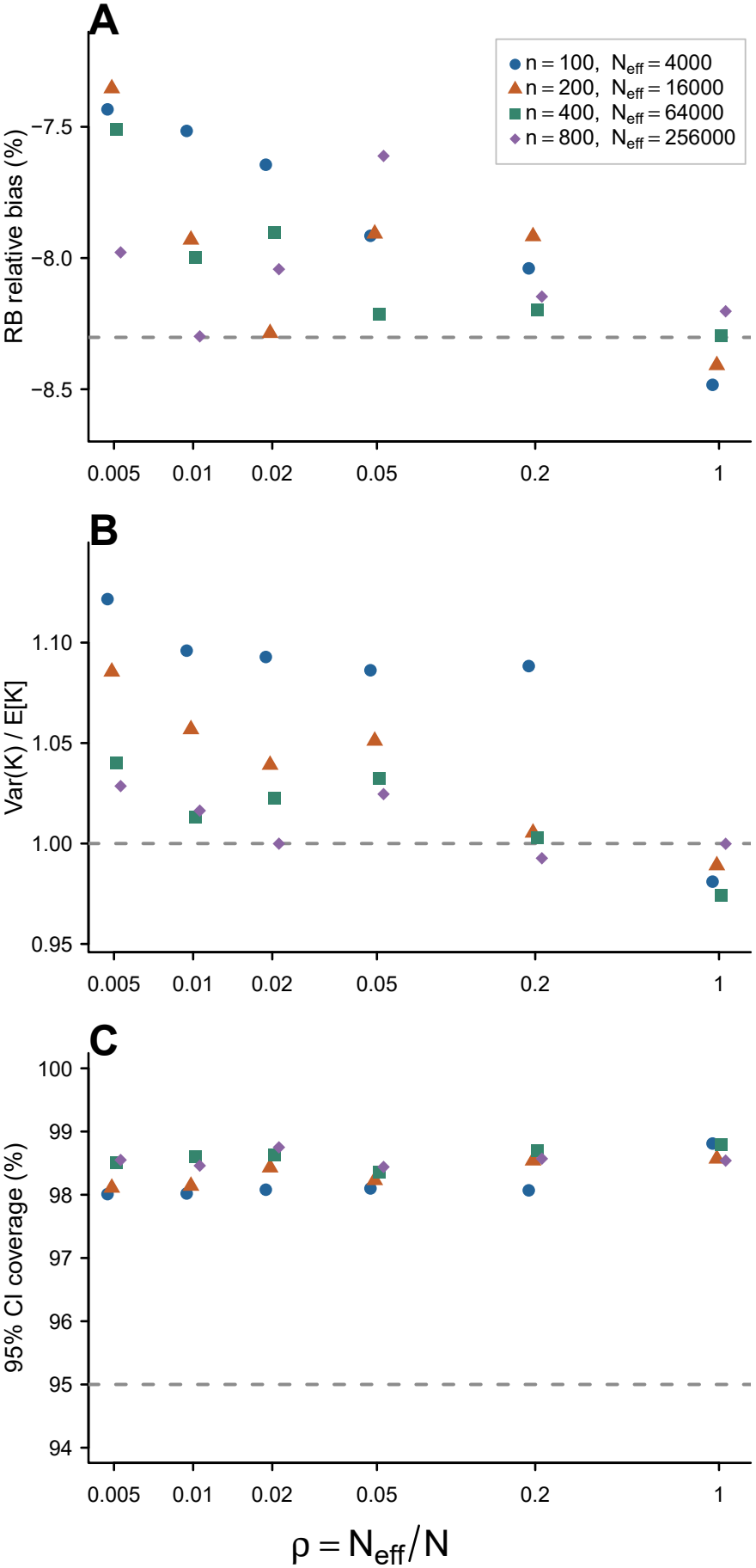
Effects of reproductive skew on the performance of the Rao–Blackwellized (RB) estimator under the individual-based reproductive model. (A) Relative bias of the RB estimator, (B) variance-to-mean ratio of the weighted kin count, *K*, and (C) empirical coverage of the approximate 95% confidence intervals. Four combinations of offspring sample size (*n*) and target effective size (*N*_eff_) were selected to yield approximately equal expected weighted kin counts (*E*[*K*] ≈ 5; bold values in Table 3). Each combination was evaluated at six levels of reproductive skew, represented by the target ratio *ρ* = *N*_eff_ /*N* (smaller values indicate greater reproductive skew), where *N* is the total number of reproductive adults. Points represent simulation results from 10,000 replicates per scenario. Dashed horizontal lines indicate the approximate theoretical relative bias under independent pair comparisons (A), the Poisson variance-to-mean ratio of one (B), and the nominal coverage probability of 95% (C). The horizontal axes are logarithmically scaled.

Reproductive skew nevertheless affected the sampling variance of the weighted kin count. The variance-to-mean ratio remained close to one under equal reproductive weights (*ρ* = 1) but tended to increase as reproductive skew was introduced (Fig. 2B). This increase was most pronounced for the smallest offspring sample size (*n* = 100), where the ratio reached 1.12 at *ρ* = 0.005. Despite these deviations from the Poisson approximation, empirical coverage of the proposed 95% confidence intervals remained between 98.0% and 98.8% across all 24 conditions (Fig. 2C), indicating conservative coverage under the sparse-kin conditions examined.

In the remaining simulation scenarios, which included larger expected weighted kin counts, reproductive skew had more pronounced effects on sampling variance and confidence interval coverage. These results, including cases of undercoverage under strong reproductive skew, are detailed in Appendix S4.2 and Table S2.

### 3.3 Sensitivity to kinship misclassification

Kinship misclassification affected the relative bias of the RB estimator in opposite directions depending on the error type (Fig. 3A). Without correction, false-negative assignments of true half-sib pairs as unrelated increased the estimated effective size, partially offsetting the negative finite-sample bias and producing positive relative bias at the highest false-negative rate. Conversely, false-positive assignments of unrelated pairs as half-sibs shifted relative bias in the negative direction. Incorporating the known false-negative probability restored the expected bias under perfect classification when false-positive assignments were absent (Fig. 3B), but did not eliminate bias caused by false-positive assignments.

**FIGURE 3.**
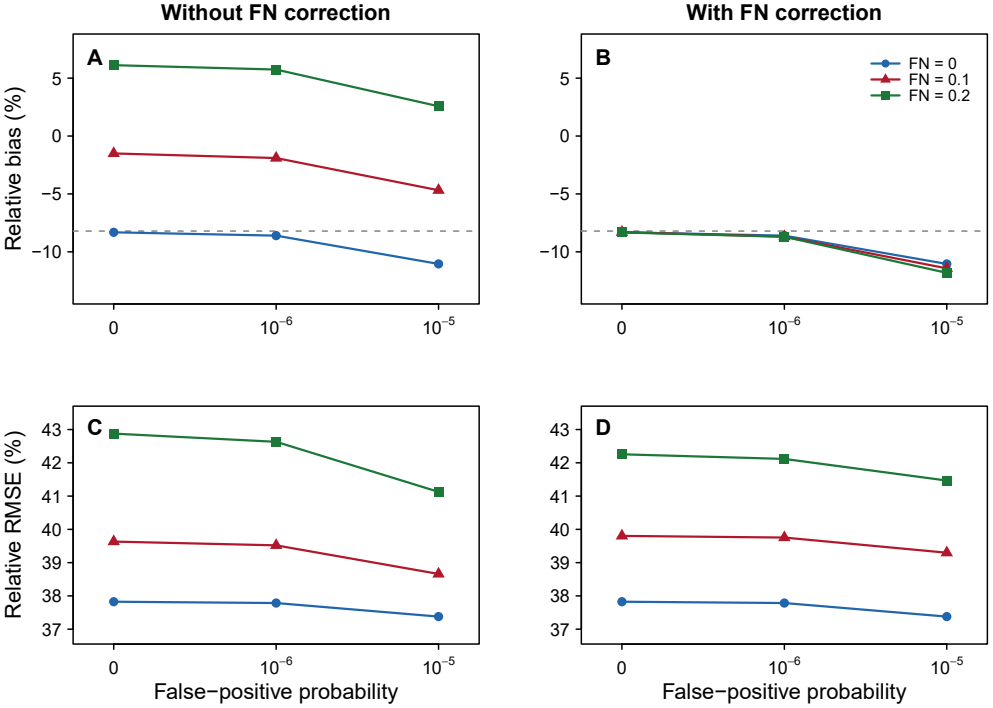
Effects of kinship misclassification on the Rao–Blackwellized (RB) estimator without (left column) and with (right column) correction for a known half-sib false-negative probability. Panels show relative bias (A, B) and relative root mean squared error (RMSE; C, D). False-positive probabilities for classifying unrelated pairs as half-sibs are shown on the horizontal axes, with colors and symbols indicating false-negative probabilities of 0, 0.1, and 0.2. Full-sib classifications were assumed to be error-free. Simulations used the multinomial pair model with *n* = 200, *E*[*K*] = 5, and *r*_FS_ = 0.1, with 100,000 replicates per scenario. The correction accounts for false negatives but not false positives.

Relative RMSE generally increased with the false-negative probability without correction (Fig. 3C). False-negative correction did not necessarily reduce RMSE because it introduced additional sampling variation (Fig. 3D). Empirical coverage of the original approximate 95% confidence intervals exceeded 97% across all nine uncorrected misclassification scenarios. These results illustrate the effects of kinship misclassification and their partial correction under a representative sparse-kin scenario, rather than establishing general robustness to classification errors.

## 4 Discussion

### 4.1 Methodological advances and estimation performance

The present study extends the Chapman-type estimator of Akita (2020), originally developed for effective mother size using maternal half-sibling pairs, to the estimation of *N*_eff_ using half-sibling and full-sibling information from both parental sexes. The key methodological advance is the construction of a Rao–Blackwellized estimator that integrates these two sibship categories while retaining finite estimates even when no sibling pairs are detected. We derived an exact expression for its finite-sample relative bias under the independent-pair model and evaluated its performance under variation in sibship composition and reproductive skew, including the dependence among pairwise comparisons arising from shared parentage. These results establish a theoretical basis for Chapman-type estimation using information from both parental sexes and multiple sibship categories.

Despite its reduced finite-sample bias, the precision of the RB estimator depends on the amount and composition of kinship information available in the sample. As shown in Fig. 1, finite-sample bias becomes substantial when the expected weighted kin count is very small, whereas relative RMSE can remain appreciable even after bias has decreased. By characterizing finite-sample bias analytically and estimation precision through simulations, our results provide a basis for evaluating the number of kin pairs needed for reliable estimation, while highlighting the effects of full-sib contributions and reproductive variation. Because the number of pairwise comparisons increases quadratically with offspring sample size, increasing the number of sampled individuals can substantially improve the expected number of detected sibling pairs.

Beyond the expected weighted kin count, we examined the effects of sibship composition (*r*_FS_) and reproductive skew (*ρ*), with dependence among pairwise comparisons arising naturally in the individual-based simulations rather than being independently manipulated. Genetically nonrandom mating, which is accommodated in the more general formulation of Wang (2009), was not examined and is discussed further in the final subsection.

At a fixed expected weighted kin count, a greater full-sib contribution increases the variance of the weighted kin count because each full-sibling pair contributes twice the weight of a half-sibling pair (Appendix S4.1). This effect may be particularly relevant under mating systems characterized by predominantly full-sibling relationships, such as strict monogamy within a reproductive season (Santiago et al., 2024). Consistent with this prediction, the RB estimator generally exhibited higher relative RMSE as *r*_FS_ increased under the multinomial pair model (Table S1). Reproductive skew and dependence among pairwise comparisons introduce additional sources of variation. Although the relative bias of the RB estimator remained relatively stable under sparse-kin conditions in our individual-based simulations (Fig. 2), stronger reproductive skew was associated with greater overdispersion in kin counts and reduced confidence interval coverage in some scenarios with larger expected kin counts (Table S2). The individual-based model incorporated dependence arising from shared parental identities, including higher-order family structure, but the effects of such dependence were not independently controlled or quantified. Consequently, the approximate confidence intervals should be interpreted with caution when family clustering is pronounced.

### 4.2 Expanding the applications of sparse sibship data to genetic and demographic monitoring

The proposed estimator may facilitate genetic and demographic monitoring in populations where sibling pairs are too rare for conventional moment estimators to yield finite estimates (Wang, 2009; Waples, 2021; Wang, 2025; Caballero et al., 2026). One potential application is genetic diversity monitoring, for which generational effective population size (*N*_e_) provides an important indicator of genetic drift and long-term evolutionary potential (Hoban et al., 2020; Clarke et al., 2024). In a global synthesis of *N*_e_ estimates, Clarke et al. (2024) retained negative and infinite estimates when positive lower confidence limits were available, using these limits as conservative substitutes for point estimates. Their findings illustrate both the practical relevance of lower confidence limits and the difficulties of interpreting imprecise *N*_e_ estimates in conservation assessments. The proposed framework provides finite point estimates together with confidence limits, including a lower limit when no sibling pairs are detected, while appropriately allowing the upper limit to remain infinite (Table 2). Such lower limits can support conservative assessments of whether *N*_e_ exceeds a specified conservation threshold, even when its precise magnitude remains uncertain. For example, a lower confidence limit exceeding a threshold provides statistical support for *N*_e_ being above that threshold under the assumed model, although the converse does not establish that the population falls below it. Importantly, the applicability of conservation thresholds depends on whether the estimated quantity corresponds to generational *N*_e_ or the effective number of breeders (*N*_b_) for a particular reproductive period.

A further application is demographic monitoring, particularly in populations experiencing substantial temporal variation in reproductive success. Sibship-based estimation directly reflects shared parentage among sampled offspring, whereas the temporal scale represented by LD-based estimates depends on the genetic markers and estimation framework, potentially leading to different responses to demographic changes (Wang, 2025; Waples, 2026; Caballero et al., 2026). When offspring are sampled from a single reproductive season, sibship-based estimates of *N*_eff_ generally correspond more closely to *N*_b_ than to generational *N*_e_, especially in species with overlapping generations (Waples, 2026; Caballero et al., 2026). Repeated sampling of successive cohorts could therefore provide information on temporal variation in *N*_b_, potentially revealing changes in the reproductive population associated with recruitment variability and environmental fluctuations (Akita, 2025, 2026). The proposed estimator may be particularly useful when the number of detected sibling pairs fluctuates considerably among cohorts, including years with no detected pairs. Although changes in *N*_b_ cannot necessarily be interpreted as proportional changes in census abundance, integrating information from sibship-based estimation, LD-based inference, and conventional demographic monitoring may provide a more comprehensive understanding of population status and its temporal dynamics. Formal combination of genetic effective-size estimates may further improve precision when the underlying methods estimate the same parameter and their covariance structure is appropriately considered (Waples, 2026).

### 4.3 Accounting for kinship misclassification

Reliable kinship classification is particularly important when sibling pairs are rare. Because unrelated pairs account for the vast majority of pairwise comparisons in sparse-kin datasets, even a small false-positive probability can generate a non-negligible number of spurious sibling pairs, leading to downward bias in effective-size estimates. This effect was evident in our sensitivity analysis (Fig. 3A,C). Experience from close-kin mark–recapture (CKMR; Bravington et al., 2016) studies provides a practical strategy for addressing this problem. Several CKMR applications have adopted stringent kinship-classification thresholds to minimize false-positive assignments while explicitly accounting for the resulting loss of true kin pairs in their demographic models (Patterson et al., 2022; Lloyd-Jones et al., 2023; Taras et al., 2024). These applications illustrate that high classification specificity can be combined with an explicit correction for incomplete kin detection.

A similar principle can be applied to the RB estimator developed here. When the half-sib detection probability is known and false-positive assignments are absent, adjusting the auxiliary binomial probability preserves the expected value of the estimator under perfect kinship classification (Appendix S4.4). Our simulations confirmed that this adjustment recovered the expected finite-sample bias under perfect classification, although it did not necessarily reduce relative RMSE (Fig. 3B,D). Thus, accounting for false negatives can remove the additional bias associated with incomplete detection, but it cannot recover the information lost when true sibling pairs are missed. Unlike the CKMR applications, which incorporate detection probabilities into kin-pair likelihoods, our correction operates directly on the RB point estimator.

Applying this approach to empirical datasets requires reliable estimation of the half-sib detection probability and careful control of false-positive classifications. In particular, misclassification may arise not only from unrelated pairs but also from other types of relatives with similar genetic relationships (Patterson et al., 2022; Taras et al., 2024). The correction considered here assumes a known, constant false-negative probability and error-free full-sib classification, whereas actual detection probabilities may vary with marker quality and other characteristics of the data. The importance of accurately estimating detection probabilities is illustrated by (Taras et al., 2024), who found that abundance estimates remained sensitive to kinship-classification thresholds despite incorporating estimated false-negative rates into their CKMR models. Furthermore, uncertainty in estimated detection probabilities and the effects of misclassification on confidence interval coverage remain to be incorporated. Integrating kinship-classification uncertainty more fully into effective-size estimation is therefore an important direction for further methodological development.

### 4.4 Limitations and future directions

Several biological assumptions remain to be addressed to extend the applicability of the proposed estimator. The relationship between sibship frequencies and *N*_eff_ adopted here corresponds to the special case of Wang (2009) formulation with *α* = 0, whereas the general formulation accounts for deviations associated with genetically nonrandom mating. Importantly, mating-system characteristics such as monogamy do not necessarily imply *α* ≠ 0, because the formation of exclusive breeding pairs does not itself require genetically nonrandom mate choice. Spatial population structure and nonrepresentative offspring sampling may also alter sibling frequencies and the effective size to which an estimate refers (Caballero et al., 2026). In species with overlapping generations, careful definition of the reproductive period and sampled cohorts is additionally necessary when interpreting estimates of *N*_b_ and *N*_e_. Extending the estimator to accommodate genetically nonrandom mating and population structure, together with more explicit treatment of overlapping generations, would broaden its applicability to natural populations with complex reproductive and demographic processes.

## Author Contributions

T. Akita: Conceptualization, Methodology, Formal analysis, Software, Validation, Writing – original draft, Writing – review and editing.

## DATA ACCESSIBILITY STATEMENT

All R code used to implement the proposed estimators, conduct the simulations, and reproduce the results presented in this study is available on GitHub (https://github.com/teTUNAakita/SibshipNe). The version of the code associated with this publication will be permanently archived on Zenodo upon acceptance.

## Supporting Information

Additional supporting information can be found online in the Supporting Information section.

