## Supplemental materials for "Bias-reduced estimation of contemporary effective population size from sparse sibship data"

### Appendix S1


**Authors:** Tetsuya Akita


**Manuscript title:** *Bias-reduced estimation of contemporary effective population size from sparse sibship data*

#### Appendix S1. Derivation of the Rao–Blackwellized estimator

##### S1.1 Auxiliary binomial formulation and Chapman correction

For each of the $M$ offspring-pair comparisons, suppose that either the maternal or paternal side is selected independently with probability $1/2$. A success is recorded if the two offspring share the selected parent. Let $Y$ denote the total number of successes across the $M$ comparisons. For a randomly chosen offspring pair, the success probability is

$$p = \frac{1}{2}P_{\mathrm{mat}} + \frac{1}{2}P_{\mathrm{pat}} = \frac{2}{N_{\mathrm{eff}}}. \tag{A1}$$

Under the pairwise-independence model,

$$Y \sim \mathrm{Binomial}(M, p). \tag{A2}$$

Direct inversion of the observed success frequency yields $2M/Y$ as an estimator of $N_{\mathrm{eff}}$, which suffers from the same inverse-count problem as the conventional moment estimator. Following Akita (2020), we instead apply a Chapman-type correction and define

$$\widehat{N}_{\mathrm{eff}}^{\mathrm{Chap}} = \frac{2(M+1)}{Y+1}. \tag{A3}$$

For $Y \sim \mathrm{Binomial}(M, p)$,

$$\begin{aligned}
E\left[\frac{1}{Y+1}\right] &= \sum_{y=0}^{M} \frac{1}{y+1}\binom{M}{y}p^y(1-p)^{M-y} \\
&= \frac{1-(1-p)^{M+1}}{(M+1)p}.
\end{aligned} \tag{A4}$$

It follows that

$$E\left[\widehat{N}_{\mathrm{eff}}^{\mathrm{Chap}}\right] = \frac{2}{p}\left[1-(1-p)^{M+1}\right]. \tag{A5}$$

Using Eq. A1,

$$E\left[\widehat{N}_{\mathrm{eff}}^{\mathrm{Chap}}\right] = N_{\mathrm{eff}}\left[1-\left(1-\frac{2}{N_{\mathrm{eff}}}\right)^{M+1}\right]. \tag{A6}$$

Thus, the Chapman-type estimator has relative bias

$$\frac{E[\widehat{N}_{\text{eff}}^{\text{Chap}}] - N_{\text{eff}}}{N_{\text{eff}}} = -\left(1 - \frac{2}{N_{\text{eff}}}\right)^{M+1}, \tag{A7}$$

which is negative and approaches zero as the expected amount of kinship information increases. For large $N_{\text{eff}}$,

$$-\left(1 - \frac{2}{N_{\text{eff}}}\right)^{M+1} \approx -\exp\left(-\frac{2M}{N_{\text{eff}}}\right). \tag{A8}$$

#### S1.2 Rao–Blackwellization

The auxiliary variable $Y$ is not directly observed because it depends on the artificial maternal-versus-paternal randomization. Conditional on the observed sibship counts $H$ and $F$, however, every full-sib pair contributes one success, whereas each exact half-sib pair contributes a success with probability $1/2$. Hence,

$$Y = F + Z, \qquad Z \mid H \sim \text{Binomial}(H, 1/2). \tag{A9}$$

The artificial randomization can therefore be removed by taking the conditional expectation of Eq. A3 given the observed counts $(H, F)$. The resulting Rao–Blackwellized estimator is

$$\begin{aligned}
\widehat{N}_{\text{eff}}^{\text{RB}} &= E\left[\widehat{N}_{\text{eff}}^{\text{Chap}} \mid H, F\right] \\
&= 2(M+1)E\left[\left.\frac{1}{F+Z+1}\right| H, F\right] \\
&= 2(M+1)\sum_{z=0}^{H}\binom{H}{z}2^{-H}\frac{1}{F+z+1}.
\end{aligned} \tag{A10}$$

Rao–Blackwellization (Casella & Berger, 2002) preserves the expectation of the Chapman-type estimator while removing variation introduced solely by the auxiliary randomization. By the law of total expectation,

$$\begin{aligned}
E\left[\widehat{N}_{\text{eff}}^{\text{RB}}\right] &= E\left[E\left[\widehat{N}_{\text{eff}}^{\text{Chap}} \mid H, F\right]\right] \\
&= E\left[\widehat{N}_{\text{eff}}^{\text{Chap}}\right].
\end{aligned} \tag{A11}$$

Consequently, under the pairwise-independence model, the RB estimator has the same relative bias as the Chapman-type estimator:

$$\frac{E[\widehat{N}_{\text{eff}}^{\text{RB}}] - N_{\text{eff}}}{N_{\text{eff}}} = -\left(1 - \frac{2}{N_{\text{eff}}}\right)^{M+1}. \tag{A12}$$

This expression depends only on $M$ and $N_{\text{eff}}$, and not on the relative contributions of half-sib and full-sib pairs.

#### S1.3 Half-sib-only form

When no full-sib pairs are observed, $F = 0$, Eq. A10 becomes

$$\widehat{N}_{\text{eff}}^{\text{RB}} = 2(M+1) \sum_{z=0}^{H} \binom{H}{z} 2^{-H} \frac{1}{z+1}. \tag{A13}$$

Using

$$\frac{1}{z+1} \binom{H}{z} = \frac{1}{H+1} \binom{H+1}{z+1},$$

we obtain

$$\begin{aligned} \widehat{N}_{\text{eff}}^{\text{RB}} &= \frac{2(M+1)}{H+1} 2^{-H} \sum_{z=0}^{H} \binom{H+1}{z+1} \\ &= \frac{2(M+1)}{H+1} 2^{-H} \left(2^{H+1} - 1\right). \end{aligned} \tag{A14}$$

Therefore,

$$\widehat{N}_{\text{eff}}^{\text{RB}} = \frac{4(M+1)}{H+1} \left(1 - 2^{-(H+1)}\right). \tag{A15}$$

This closed-form expression applies when no full-sib pairs are observed.

#### S1.4 Dependence of the RB estimator on half-sib and full-sib counts

The conventional moment estimator depends on the observed sibship counts only through the weighted kin count

$$K = H + 2F.$$

This reduction is possible because $K$ is proportional to the empirical estimate of the total parental-sharing probability, $Q_{\text{HS}} + 2Q_{\text{FS}}$. By contrast, the Rao–Blackwellized estimator cannot in general be written as a function of $K$ alone.

Recall that, conditional on the observed half-sib and full-sib counts, the auxiliary success count $Y$ can be expressed as

$$Y = F + Z, \qquad Z \mid H \sim \text{Binomial}(H, 1/2). \tag{A16}$$

The conditional mean of $Y$ is

$$E[Y \mid H, F] = F + \frac{H}{2} = \frac{K}{2}, \tag{A17}$$

so configurations having the same value of $K$ have the same conditional mean of the auxiliary count. However, the conditional variance is

$$\text{Var}(Y \mid H, F) = \frac{H}{4}, \tag{A18}$$

which depends on $H$ separately. Thus, two sibship configurations with the same weighted count $K$ can have different conditional distributions of $Y$.

Because the Chapman-type estimator is a nonlinear function of $Y$,

$$\widehat{N}_{\text{eff}}^{\text{Chap}} = \frac{2(M+1)}{Y+1},$$

its conditional expectation depends on the full distribution of $Y$, rather than only on $E[Y \mid H, F]$. Consequently,

$$E\left[\left.\frac{1}{Y+1}\right| H, F\right]$$

cannot in general be determined from $K$ alone.

A simple example is provided by two sibship configurations with $K = 2$. If $(H, F) = (2, 0)$, then

$$Y \sim \text{Binomial}(2, 1/2),$$

and the Rao–Blackwellized estimator is

$$\widehat{N}_{\text{eff}}^{\text{RB}} = \frac{7}{6}(M+1). \tag{A19}$$

If instead $(H, F) = (0, 1)$, then $Y = 1$ deterministically, giving

$$\widehat{N}_{\text{eff}}^{\text{RB}} = M + 1. \tag{A20}$$

Thus, although both configurations have the same weighted kin count $K = 2$ and therefore give the same conventional moment estimate, they yield different Rao–Blackwellized estimates. The distinction arises because half-sib pairs contribute stochastically to the auxiliary count, whereas full-sib pairs contribute deterministically. Accordingly, the exact Rao–Blackwellized estimator must retain the separate information contained in $H$ and $F$.

### Appendix S2. Derivation of confidence intervals for sparse kin counts

#### S2.1 Scaled-Poisson approximation

We derive an approximate confidence interval for $N_{\mathrm{eff}}$ from the sampling distribution of the weighted kin count $K = H + 2F$. Because the interval is constructed from the sampling distribution of $K$ rather than that of a particular estimator of $N_{\mathrm{eff}}$, its construction does not depend on the choice of point estimator. We first consider the multinomial pair model, in which offspring-pair comparisons are treated as independent and each pair is classified as an exact half-sib, a full-sib, or an unrelated pair.

Let $W_i$ denote the contribution of the $i$th pairwise comparison to $K$, taking values 0, 1, and 2 with probabilities $1 - Q_{\mathrm{HS}} - Q_{\mathrm{FS}}$, $Q_{\mathrm{HS}}$, and $Q_{\mathrm{FS}}$, respectively. Then,

$$K = \sum_{i=1}^{M} W_i.$$

The first two moments of $W_i$ are

$$\begin{aligned} E[W_i] &= Q_{\mathrm{HS}} + 2Q_{\mathrm{FS}}, \\ E[W_i^2] &= Q_{\mathrm{HS}} + 4Q_{\mathrm{FS}}. \end{aligned}$$

Consequently, under the pairwise-independence model,

$$E[K] = M(Q_{\mathrm{HS}} + 2Q_{\mathrm{FS}}) = \frac{4M}{N_{\mathrm{eff}}} \equiv \mu, \tag{A21}$$

and

$$\mathrm{Var}(K) = M\left[Q_{\mathrm{HS}} + 4Q_{\mathrm{FS}} - (Q_{\mathrm{HS}} + 2Q_{\mathrm{FS}})^2\right]. \tag{A22}$$

When sibship probabilities are small, the quadratic term in Eq. A22 is negligible, yielding

$$\mathrm{Var}(K) \approx M(Q_{\mathrm{HS}} + 4Q_{\mathrm{FS}}). \tag{A23}$$

We define the dispersion factor

$$\delta = \frac{Q_{\mathrm{HS}} + 4Q_{\mathrm{FS}}}{Q_{\mathrm{HS}} + 2Q_{\mathrm{FS}}}, \qquad 1 \leq \delta \leq 2. \tag{A24}$$

Combining Eqs. A21 and A23 gives

$$\mathrm{Var}(K) \approx \delta\mu. \tag{A25}$$

The factor $\delta$ accounts for the additional sampling variance arising from the double contribution of full-sib pairs to the weighted kin count. It approaches 1 when half-sib pairs dominate and 2 when full-sib pairs dominate.

Following the scaled-Poisson approximation for weighted Poisson events (Böhm & Zech, 2010), we approximate the distribution of $K$ as

$$K \approx \delta X, \qquad X \sim \mathrm{Poisson}(\nu), \tag{A26}$$

where

$$\nu = \frac{\mu}{\delta} = \frac{4M}{\delta N_{\text{eff}}}. \tag{A27}$$

This approximation reproduces the first two moments of $K$ in the sparse-kin limit because

$$E[\delta X] = \delta\nu = \mu, \qquad \text{Var}(\delta X) = \delta^2\nu = \delta\mu.$$

The scaled-Poisson representation is a moment-matching approximation rather than an exact distributional identity. In particular, it does not explicitly account for dependencies among offspring-pair comparisons arising from shared individuals or larger sibship clusters. These dependencies may introduce additional sampling variance beyond that represented by $\delta$.

#### S2.2 Confidence interval construction

For $K > 0$, the unknown dispersion factor is estimated by replacing the sibship probabilities in Eq. A24 with their observed frequencies:

$$\widehat{\delta} = \frac{H + 4F}{H + 2F}. \tag{A28}$$

The corresponding effective Poisson count is

$$X_{\text{eff}} = \frac{K}{\widehat{\delta}} = \frac{(H + 2F)^2}{H + 4F}. \tag{A29}$$

For an observed positive count $x$ from a Poisson distribution with mean $\nu$, the confidence limits for $\nu$ can be obtained by exploiting the exact relationship between Poisson tail probabilities and chi-square cumulative probabilities:

$$P(X \geq x) = P(\chi^2_{2x} \leq 2\nu), \qquad P(X \leq x) = P(\chi^2_{2(x+1)} > 2\nu).$$

By equating the corresponding tail probabilities to $\alpha/2$ and solving for $\nu$, we obtain the equal-tailed $100(1 - \alpha)\%$ confidence limits

$$\nu_{\text{L}} = \frac{1}{2}\chi^2_{2x,\alpha/2}, \qquad \nu_{\text{U}} = \frac{1}{2}\chi^2_{2(x+1),1-\alpha/2}, \tag{A30}$$

where $\chi^2_{d,q}$ denotes the $q$ quantile of a chi-square distribution with $d$ degrees of freedom.

We extend these limits to the scaled-Poisson approximation by substituting $X_{\text{eff}}$ for $x$. Although $X_{\text{eff}}$ is not necessarily an integer, the chi-square quantiles are well defined for positive noninteger degrees of freedom, allowing this approximation to be applied directly. From Eq. A27,

$$N_{\text{eff}} = \frac{4M}{\delta\nu}.$$

Because this transformation is decreasing in $\nu$, the confidence limits are reversed upon inversion. Replacing $\delta$ with $\widehat{\delta}$ gives

$$\begin{aligned} N_{\text{eff,L}} &\approx \frac{8M}{\widehat{\delta}\,\chi^2_{2(X_{\text{eff}}+1),\,1-\alpha/2}}, \\ N_{\text{eff,U}} &\approx \frac{8M}{\widehat{\delta}\,\chi^2_{2X_{\text{eff}},\,\alpha/2}}. \end{aligned} \tag{A31}$$

For a 95% confidence interval, $\alpha = 0.05$, yielding the expression reported in the main text.

Two sources of approximation should be distinguished. First, the scaled-Poisson distribution matches the first two moments of the weighted kin count but does not necessarily reproduce its full sampling distribution. Second, $X_{\text{eff}}$ is generally non-integer and $\widehat{\delta}$ is estimated from the same sibship counts used to construct the interval. Thus, extending the Poisson confidence limits to $X_{\text{eff}}$ and treating $\widehat{\delta}$ as fixed does not provide an exact confidence interval.

An important special case occurs when no full-sib pairs are observed but at least one half-sib pair is detected ($F = 0$ and $H > 0$). In this case,

$$\widehat{\delta} = 1, \qquad X_{\text{eff}} = H.$$

Equation A31 can therefore be applied without modification. However, $F = 0$ in the observed sample does not imply $Q_{\text{FS}} = 0$ in the underlying population. In particular, the true dispersion factor may exceed 1 even when its plug-in estimate equals 1. The resulting interval should therefore not be interpreted as an exact confidence interval under a population model without full-sib pairs. Instead, it remains an approximate interval whose coverage may be affected by uncertainty in the unobserved full-sib contribution.

##### S2.3 Zero observed kin pairs

When no kin pairs are observed ($H = F = 0$), the weighted kin count is $K = 0$, and the plug-in estimator $\widehat{\delta}$ in Eq. A28 is undefined. The observed data provide no information about the relative contributions of half-sib and full-sib pairs to the dispersion factor.

For a zero count under a Poisson model, the equal-tailed confidence limits for the mean $\nu$ are

$$\nu_{\text{L}} = 0, \qquad \nu_{\text{U}} = -\log(\alpha/2).$$

Substituting these limits into the relationship between $\nu$ and $N_{\text{eff}}$ gives, for a specified $\delta$,

$$N_{\text{eff,L}}(\delta) = \frac{4M}{-\delta \log(\alpha/2)}, \qquad N_{\text{eff,U}} = \infty. \tag{A32}$$

Because $1 \leq \delta \leq 2$, the lower confidence limit in Eq. A32 decreases monotonically with $\delta$. We therefore select $\delta = 2$, which gives the smallest lower limit over the admissible range of dispersion factors.

For $\alpha = 0.05$, the resulting interval is

$$N_{\text{eff,L}} = \frac{2M}{-\log(0.025)}, \qquad N_{\text{eff,U}} = \infty. \tag{A33}$$

This choice is conservative within the assumed scaled-Poisson approximation because it uses the smallest lower confidence limit permitted by the unknown dispersion factor. It does not, however, guarantee exact 95% coverage under the original multinomial model or under sampling models with dependent offspring-pair comparisons.

The zero-kin interval also illustrates an important distinction between point estimation and uncertainty quantification. Although the Rao–Blackwellized estimator remains finite when $H = F = 0$, the absence of observed kin pairs does not establish a finite upper bound on $N_{\text{eff}}$. The frequentist coverage properties of the proposed intervals, including the zero-kin and no-observed-full-sib cases, are evaluated through simulation in the main text.

### Appendix S3. Theoretical conditional bias of the conventional moment estimator

Under the independent-pair model, each of the $M$ offspring-pair comparisons is classified independently as an exact half-sib, full-sib, or unrelated pair, with probabilities $Q_{\mathrm{HS}}$, $Q_{\mathrm{FS}}$, and $Q_{\mathrm{U}} = 1 - Q_{\mathrm{HS}} - Q_{\mathrm{FS}}$, respectively. Thus,

$$(H, F, M - H - F) \sim \mathrm{Multinomial}(M;\, Q_{\mathrm{HS}}, Q_{\mathrm{FS}}, Q_{\mathrm{U}}). \tag{A34}$$

The conventional moment estimator is

$$\widehat{N}_{\mathrm{eff}}^{\mathrm{moment}} = \frac{4M}{K}, \qquad K = H + 2F. \tag{A35}$$

Because this estimator is infinite when $K = 0$, its unconditional expectation is infinite whenever $P(K = 0) > 0$. We therefore consider its relative bias conditional on observing at least one kin pair:

$$\mathrm{RBias}_{\mathrm{moment}|K>0} = \frac{E[\widehat{N}_{\mathrm{eff}}^{\mathrm{moment}} \mid K > 0]}{N_{\mathrm{eff}}} - 1 = E[K] E\left[ \frac{1}{K} \middle| K > 0 \right] - 1, \tag{A36}$$

where $E[K] = 4M/N_{\mathrm{eff}}$.

To evaluate the conditional expectation, let $p_k = P(K = k)$. The probability generating function of $K$ is

$$G_K(z) = \left( Q_{\mathrm{U}} + Q_{\mathrm{HS}} z + Q_{\mathrm{FS}} z^2 \right)^M = \sum_{k=0}^{2M} p_k z^k. \tag{A37}$$

The probabilities $p_k$ are obtained as the coefficients of $z^k$ in the polynomial expansion of $G_K(z)$. Since conditioning on $K > 0$ renormalizes these probabilities by $1 - p_0$, we obtain

$$E\left[ \frac{1}{K} \middle| K > 0 \right] = \frac{1}{1 - p_0} \sum_{k=1}^{2M} \frac{p_k}{k}, \tag{A38}$$

where $p_0 = Q_{\mathrm{U}}^M$. Substitution into Eq. A36 gives

$$\mathrm{RBias}_{\mathrm{moment}|K>0} = \frac{E[K]}{1 - p_0} \sum_{k=1}^{2M} \frac{p_k}{k} - 1. \tag{A39}$$

The probabilities $p_k$ can be calculated recursively without explicitly expanding the generating function, using the approach of De Pril (1985). Differentiating Eq. A37 yields

$$G_K'(z) = M \left( Q_{\mathrm{HS}} + 2 Q_{\mathrm{FS}} z \right) \left( Q_{\mathrm{U}} + Q_{\mathrm{HS}} z + Q_{\mathrm{FS}} z^2 \right)^{M-1}.$$

Multiplying both sides by $Q_{\mathrm{U}} + Q_{\mathrm{HS}} z + Q_{\mathrm{FS}} z^2$ gives

$$\left( Q_{\mathrm{U}} + Q_{\mathrm{HS}} z + Q_{\mathrm{FS}} z^2 \right) G_K'(z) = M \left( Q_{\mathrm{HS}} + 2 Q_{\mathrm{FS}} z \right) G_K(z). \tag{A40}$$

Substituting the power series representations

$$G_K(z) = \sum_{j=0}^{2M} p_j z^j, \qquad G_K'(z) = \sum_{j=1}^{2M} j p_j z^{j-1}$$

into Eq. A40 and equating coefficients of $z^{k-1}$ on both sides yields

$$kQ_{\mathrm{U}}p_k + (k-1)Q_{\mathrm{HS}}p_{k-1} + (k-2)Q_{\mathrm{FS}}p_{k-2} = MQ_{\mathrm{HS}}p_{k-1} + 2MQ_{\mathrm{FS}}p_{k-2},$$

where $p_{-1} = 0$. Rearranging this equality for $p_k$ gives the recurrence

$$p_k = \frac{Q_{\mathrm{HS}}(M-k+1)p_{k-1} + Q_{\mathrm{FS}}(2M-k+2)p_{k-2}}{kQ_{\mathrm{U}}}, \tag{A41}$$

for $k = 1, \ldots, 2M$, with the initial conditions $p_{-1} = 0$ and $p_0 = Q_{\mathrm{U}}^{M}$, provided $Q_{\mathrm{U}} > 0$.

Equations A39 and A41 provide the theoretical conditional relative bias of the moment estimator under the independent-pair model, without Monte Carlo approximation. Unlike the relative bias of the Rao–Blackwellized estimator (Appendix S1), this quantity generally depends on the relative contributions of half-sib and full-sib pairs, even when $E[K]$ is held constant. These expressions were used to calculate the theoretical moment-estimator bias curve in Fig. 1A in the main text.

### Appendix S4. Additional simulation results

This appendix provides additional details of the simulation procedures and performance measures used to evaluate the conventional moment estimator, the Rao–Blackwellized estimator, and the proposed confidence intervals. Three simulation models were considered: a multinomial pair model, an individual-based reproductive model, and a sensitivity analysis incorporating kinship misclassification.

#### S4.1 Multinomial pair model

We evaluated the finite-sample performance of the conventional moment estimator, the Rao–Blackwellized estimator, and the proposed confidence intervals under a multinomial pair model. In this model, offspring-pair comparisons were assumed to be independent, and sibship relationships were classified without error. The numbers of exact half-sib pairs ($H$), full-sib pairs ($F$), and unrelated pairs were generated from a multinomial distribution with $M = {}_{n}\mathrm{C}_{2}$ trials.

The sibship probabilities were parameterized using the true effective size $N_{\mathrm{eff}}$ and the proportion of the expected weighted kin count attributable to full-sib pairs, $r_{\mathrm{FS}}$:

$$Q_{\mathrm{HS}} = \frac{4(1 - r_{\mathrm{FS}})}{N_{\mathrm{eff}}}, \qquad Q_{\mathrm{FS}} = \frac{2r_{\mathrm{FS}}}{N_{\mathrm{eff}}}.$$

This parameterization allows the relative contributions of half-sib and full-sib pairs to vary while holding $N_{\mathrm{eff}}$ constant. Under this parameterization, the dispersion factor defined in Eq. (A24) can be expressed as

$$\delta = 1 + r_{\mathrm{FS}}. \tag{A42}$$

Substituting this parameterization into Eq. (A22), the variance of the weighted kin count can be expressed as

$$\mathrm{Var}(K) = E[K](1 + r_{\mathrm{FS}}) - \frac{E[K]^2}{M}. \tag{A43}$$

Thus, at a fixed $E[K]$, the variance increases with $r_{\mathrm{FS}}$, approaching a twofold increase from $r_{\mathrm{FS}} = 0$ to $r_{\mathrm{FS}} = 1$ when sibship probabilities are small. This relationship concerns the variance of the weighted kin count rather than the RMSE of the nonlinear RB estimator, which was evaluated by simulation.

We fixed the offspring sample size at $n = 200$ ($M = 19{,}900$) and considered eight expected weighted kin counts, $E[K] = 0.5$, 1, 2, 3, 5, 8, 12, and 20. The full-sib contribution $r_{\mathrm{FS}}$ was set to 0, 0.1, 0.25, 0.5, 0.75, and 1. For each of the 48 parameter combinations, 100,000 replicate datasets were generated.

For each replicate, we calculated the conventional moment estimator, the Rao–Blackwellized estimator, and the proposed 95% confidence interval. The dispersion factor $\delta$ was estimated from the observed sibship counts, except when $K = 0$, for which $\delta = 2$ was used as described in Appendix S2.3.

The relative bias of the Rao–Blackwellized estimator was calculated as

$$\mathrm{RBias} = \frac{1}{R} \sum_{r=1}^{R} \left( \frac{\widehat{N}_{\mathrm{eff},r}^{\mathrm{RB}}}{N_{\mathrm{eff}}} - 1 \right), \tag{A44}$$

where $R$ denotes the number of simulation replicates. We compared the simulated relative bias with the theoretical expectation derived in Appendix S1,

$$\mathrm{RBias}_{\mathrm{theory}} = -\left(1 - \frac{2}{N_{\mathrm{eff}}}\right)^{M+1}. \tag{A45}$$

This comparison was used to assess agreement between the analytical finite-sample bias and the simulation results across different full-sib contributions.

To evaluate overall estimation error, we calculated the relative root mean squared error (RRMSE) as

$$\mathrm{RRMSE} = \sqrt{\frac{1}{R}\sum_{r=1}^{R}\left(\frac{\widehat{N}_{\mathrm{eff},r}^{\mathrm{RB}}}{N_{\mathrm{eff}}} - 1\right)^2}. \tag{A46}$$

Because the Rao–Blackwellized estimator remains finite for all observed sibship configurations, its relative bias and RRMSE were calculated across all replicates. In contrast, the conventional moment estimator is infinite when $K = 0$. We therefore calculated its relative bias and RRMSE conditional on $K > 0$, using the same definitions but restricting the averages to replicates with finite estimates. The probability of obtaining an infinite moment estimate, $P(K = 0)$, was recorded separately.

Empirical coverage of the proposed confidence interval was calculated as

$$\widehat{C} = \frac{1}{R}\sum_{r=1}^{R} I\left(N_{\mathrm{eff,L},r} \leq N_{\mathrm{eff}} \leq N_{\mathrm{eff,U},r}\right), \tag{A47}$$

where $I(\cdot)$ is an indicator function. We also recorded the proportion of intervals with infinite upper confidence limits.

In addition to unconditional coverage, we evaluated coverage conditional on observing no full-sib pairs ($F = 0$), as well as conditional on $F = 0$ and $H > 0$. These analyses were intended to assess interval behavior when full-sib pairs were absent from the observed sample, even though the underlying full-sib probability could be positive. The latter condition excludes zero-kin observations and therefore allows the plug-in dispersion estimate $\widehat{\delta} = 1$ to be evaluated separately from the special treatment applied when $K = 0$. Conditional coverage was treated as a diagnostic measure rather than as a separate requirement for nominal 95% coverage.

The complete results for all 48 parameter combinations, including relative bias, relative RMSE, the probability of infinite moment estimates, unconditional confidence interval coverage, and conditional coverage for $F = 0$, are summarized in Table S1.

#### S4.2 Individual-based reproductive model

We conducted individual-based simulations to evaluate the effects of reproductive skew and dependence among offspring-pair comparisons. Unlike the multinomial pair model, offspring relationships were generated from parental identities, allowing multiple sampled offspring to share the same parent. Although the proposed estimator accommodates unequal maternal and paternal sharing probabilities, we assumed equal numbers of female and male parents with identical reproductive-weight distributions for simplicity.

Within each sex, each parent was assigned a reproductive weight independently drawn from a gamma distribution with shape parameter $a$ and unit scale. The weights were normalized within each sex to obtain parental contribution probabilities:

$$p_{s,i} = \frac{w_{s,i}}{\sum_{j=1}^{N_s} w_{s,j}}, \qquad w_{s,i} \sim \text{Gamma}(a, 1), \tag{A48}$$

where $s$ denotes parental sex and $N_s = N/2$ is the number of potential parents of that sex. The gamma scale parameter does not affect the normalized contribution probabilities.

We controlled reproductive skew using the target ratio $\rho = N_{\text{eff}}/N$. Conditional on the reproductive weights, the probability that two offspring share a parent of sex $s$ is given by $\sum_{i=1}^{N_s} p_{s,i}^2$. For large parental populations, the law of large numbers gives

$$\sum_{i=1}^{N_s} p_{s,i}^2 = \frac{\sum_{i=1}^{N_s} w_{s,i}^2}{\left(\sum_{i=1}^{N_s} w_{s,i}\right)^2} \approx \frac{E[w^2]}{N_s E[w]^2},$$

where $w$ denotes a reproductive weight drawn from the common distribution for both sexes. Because $N_s = N/2$, the maternal and paternal sharing probabilities are both approximately $2E[w^2]/(NE[w]^2)$. Using the relationship $1/N_{\text{eff}} = (P_{\text{mat}} + P_{\text{pat}})/4$ defined in the main text, we obtain

$$\rho \approx \frac{E[w]^2}{E[w^2]} = \frac{1}{1 + \text{CV}_w^2},$$

where $\text{CV}_w$ is the coefficient of variation of the reproductive weights. For gamma-distributed weights with shape parameter $a$, $E[w] = a$ and $E[w^2] = a(a + 1)$. Thus,

$$\rho \approx \frac{a}{a + 1}. \tag{A49}$$

Accordingly, for $\rho < 1$, the shape parameter was specified as

$$a = \frac{\rho}{1 - \rho}. \tag{A50}$$

For $\rho = 1$, all parents within each sex were assigned equal reproductive weights. We considered $\rho = 1$, 0.2, 0.05, 0.02, 0.01, and 0.005.

##### Marginal parental-sharing probabilities

For computational efficiency, we integrated out the gamma-distributed reproductive weights rather than explicitly generating weights for every potential parent. Because normalized independent gamma variables follow a symmetric Dirichlet distribution, parental identities could be generated from the equivalent Dirichlet–multinomial model using sequential sampling. This procedure preserves the joint distribution of parental identities under the original gamma-weight model, including dependence among offspring-pair comparisons.

For each sex $s$, the marginal probability that two sampled offspring share a parent is

$$q_s = E\left[\sum_{i=1}^{N_s} p_{s,i}^2\right] = \frac{a + 1}{N_s a + 1}. \tag{A51}$$

For $\rho = 1$, parental contribution probabilities are equal and $q_s = 1/N_s$. The corresponding marginal probabilities of full-sib and exact half-sib relationships are

$$
\begin{aligned}
Q_{\mathrm{FS}} &= q_{\mathrm{f}} q_{\mathrm{m}}, \\
Q_{\mathrm{HS}} &= q_{\mathrm{f}} + q_{\mathrm{m}} - 2 q_{\mathrm{f}} q_{\mathrm{m}},
\end{aligned}
\tag{A52}
$$

where $q_{\mathrm{f}}$ and $q_{\mathrm{m}}$ are the marginal maternal and paternal sharing probabilities corresponding to $P_{\mathrm{mat}}$ and $P_{\mathrm{pat}}$ in the main text, respectively. These expressions follow from the independence of maternal and paternal reproductive weights and the conditional independence of maternal and paternal assignments given these weights.

The reference effective size was defined from the marginal parental-sharing probabilities as

$$
N_{\mathrm{eff,true}} = \frac{4}{q_{\mathrm{f}} + q_{\mathrm{m}}}. \tag{A53}
$$

Because the two sexes had equal numbers of parents and identical reproductive-weight distributions, $q_{\mathrm{f}} = q_{\mathrm{m}}$. Consequently, the expected full-sib contribution satisfies

$$
r_{\mathrm{FS}} = \frac{2Q_{\mathrm{FS}}}{Q_{\mathrm{HS}} + 2Q_{\mathrm{FS}}} = \frac{2}{N_{\mathrm{eff,true}}}. \tag{A54}
$$

Thus, the individual-based model preserves the same relationship between the full-sib contribution and effective size as the primary multinomial simulation, while allowing dependence among offspring-pair comparisons.

Estimator performance was evaluated against the effective size defined from marginal parental-sharing probabilities, obtained by averaging parental-sharing probabilities over reproductive-weight realizations, rather than against the effective size conditional on a particular realization of those weights. The latter would be given by

$$
N_{\mathrm{eff,realized}} = \frac{4}{\sum_i p_{\mathrm{f},i}^2 + \sum_j p_{\mathrm{m},j}^2}. \tag{A55}
$$

Because the reproductive weights were integrated out, this realized quantity was not calculated for individual replicates in the main simulations.

Under this symmetric simulation design, the marginal effective size satisfies

$$
N_{\mathrm{eff,true}} = \frac{2(N_s a + 1)}{a + 1}. \tag{A56}
$$

Consequently, the relationship between the marginal effective-size ratio and the gamma shape parameter, including the finite-population correction, is

$$
\frac{N_{\mathrm{eff,true}}}{N} = \frac{a + 1/N_s}{a + 1}. \tag{A57}
$$

The numbers of potential parents were selected to obtain the specified target marginal effective sizes, subject to integer rounding. The specified target ratio may therefore differ slightly from the actual marginal effective-size ratio because of integer rounding.

#### Simulation design and performance measures

For each simulated dataset, maternal and paternal identities were assigned independently to sampled offspring, with parental identities within each sex following the Dirichlet–multinomial distribution. Two offspring sharing only their mother were classified as maternal half-sibs, those sharing only their father as paternal half-sibs, and those sharing both parents as full-sibs. The observed counts $H$ and $F$ were obtained by examining all pairs of sampled offspring.

We considered four offspring sample sizes, $n = 100$, 200, 400, and 800, and four target effective sizes, $N_{\mathrm{eff}} = 4{,}000$, 16,000, 64,000, and 256,000. Combined with the six reproductive-skew levels, these settings yielded 96 parameter combinations. We generated 10,000 replicate datasets for each combination.

The simulation design included four combinations of offspring sample size and target effective size with approximately equal expected weighted kin counts ($E[K] \approx 5$; Table 3 in the main text. These 24 scenarios, comprising four combinations and six reproductive-skew levels, were selected for Fig. 2 in the main text to assess estimator performance under sparse-kin conditions. The remaining 72 scenarios provided a broader assessment of performance across expected kin counts.

For each replicate, we calculated the conventional moment estimator, the Rao–Blackwellized estimator, and the proposed 95% confidence interval. Relative bias, relative root mean squared error (RMSE), and empirical confidence interval coverage were evaluated using the marginal effective size in Eq. (A53) as the reference value. The conventional moment estimator was evaluated conditional on $K > 0$, and the probability of an infinite estimate, $P(K = 0)$, was recorded separately, as in Appendix S4.1.

We additionally examined confidence interval coverage conditional on the absence of observed full-sib pairs ($F = 0$). These conditional summaries were used to diagnose interval behavior in sparse-data configurations and were not interpreted as independent requirements for nominal 95% coverage.

To assess departures from the pairwise-independence assumption, we calculated the variance-to-mean ratio of the weighted kin count across simulation replicates:

$$\mathrm{VMR}(K) = \frac{\mathrm{Var}(K)}{E[K]}. \tag{A58}$$

Under the multinomial pair model, this ratio is approximately equal to the dispersion factor $\delta$ when sibship probabilities are small. In the individual-based model, however, pairwise comparisons involving overlapping offspring can be dependent, and the random parental contribution probabilities can introduce additional dependence among comparisons. Consequently, the observed variance of $K$ need not follow the pair-independent approximation. Because the expected full-sib contribution was small in the simulated populations, the pair-independent dispersion factor was close to one, making deviations from this benchmark informative about additional variation associated with family structure.

##### Results beyond the sparse-kin regime

At larger expected weighted kin counts, reproductive skew had a more pronounced effect on the variance of kin counts and confidence interval coverage (Table S2). For example, at $E[K] = 319.6$ and $N_{\mathrm{eff}} = 4{,}000$, the variance-to-mean ratio increased from 0.99 under equal reproductive weights to 1.95 at $\rho = 0.005$, while the relative RMSE of the RB estimator increased from 5.6% to 7.8%. Empirical coverage declined from 95.2% to 84.6%, despite the relative bias remaining below 0.3% in magnitude. These findings suggest that dependence among offspring-pair comparisons can compromise interval coverage even when point-estimation bias is small. The complete numerical results for all 96 parameter combinations are provided in Table S2.

#### S4.3 Sensitivity to kinship misclassification

We conducted a sensitivity analysis to examine how kinship misclassification affects point estimation and confidence interval coverage under sparse-kin conditions. The analysis focused on two error types: false-positive classification of unrelated pairs as exact half-sibs and false-negative classification of true half-sibs as unrelated. Full-sib classifications were assumed to be error-free. These simplified error scenarios were intended to illustrate the direction and magnitude of estimation errors rather than to establish acceptable misclassification thresholds.

We used the multinomial pair model described in Appendix S4.1, with an offspring sample size of $n = 200$ ($M = 19{,}900$), an expected weighted kin count of $E[K] = 5$, and a full-sib contribution of $r_{\mathrm{FS}} = 0.1$. These settings correspond to a true effective size of $N_{\mathrm{eff}} = 15{,}920$, with expected half-sib and full-sib counts of 4.5 and 0.25, respectively. We considered false-positive probabilities ($\varepsilon_{\mathrm{FP}}$) of 0, $10^{-6}$, and $10^{-5}$ per unrelated pair, and false-negative probabilities ($\varepsilon_{\mathrm{FN}}$) of 0, 0.1, and 0.2 per true half-sib pair, yielding nine error scenarios.

For each replicate, true half-sib ($H_{\mathrm{true}}$), full-sib ($F_{\mathrm{true}}$), and unrelated ($U_{\mathrm{true}}$) pair counts were first generated from the multinomial distribution. False-negative and false-positive counts were then generated independently, conditional on the true pair counts, as

$$B_{\mathrm{FN}} \sim \mathrm{Binomial}(H_{\mathrm{true}}, \varepsilon_{\mathrm{FN}}), \qquad B_{\mathrm{FP}} \sim \mathrm{Binomial}(U_{\mathrm{true}}, \varepsilon_{\mathrm{FP}}). \tag{A59}$$

The observed counts were calculated as $H = H_{\mathrm{true}} - B_{\mathrm{FN}} + B_{\mathrm{FP}}$ and $F = F_{\mathrm{true}}$. Misclassification events were assumed to be independent across pairs conditional on their true relationships. The same underlying true pair counts were used across all nine scenarios, with 100,000 replicate datasets generated for each scenario.

The RB estimator and its approximate 95% confidence intervals were calculated from the observed counts without correcting for misclassification. Relative bias, relative RMSE, and empirical confidence interval coverage were evaluated against the true effective size before misclassification.

As shown in Fig. 3 in the main text, false-negative and false-positive classifications shifted the bias of the RB estimator in opposite directions. The former increased relative bias, whereas the latter decreased it. Relative RMSE generally increased with the false-negative probability, while confidence interval coverage remained above the nominal 95% level across all nine scenarios.

Because the analysis was restricted to a representative sparse-kin scenario with independent pairwise classification errors, these results describe sensitivity under the specified conditions rather than general robustness to kinship misclassification. We next examine whether the resulting estimation bias can be reduced when the half-sib false-negative probability is known.

#### S4.4 Correction for a known half-sib false-negative probability

We considered an extension of the RB estimator that accounts for a known false-negative probability for exact half-sib detection. Using the misclassification model described in Appendix S4.3, we first assume that unrelated pairs are never falsely classified as half-sibs ($\varepsilon_{\mathrm{FP}} = 0$), while full-sib classifications are error-free. Let $s = 1 - \varepsilon_{\mathrm{FN}}$ denote the probability of correctly detecting a true half-sib pair. Under independent classification errors, the observed half-sib count satisfies $H \mid H_{\mathrm{true}} \sim \mathrm{Binomial}(H_{\mathrm{true}}, s)$.

The original RB estimator uses an auxiliary binomial count with success probability $1/2$ for each true half-sib pair. To preserve this probability after imperfect detection, we replace the auxiliary success probability with $\pi = 1/(2s)$. For $s \geq 1/2$, the resulting corrected estimator is

$$\widehat{N}_{\text{eff,RB}}^{(\text{FN})} = 2(M+1)\sum_{z=0}^{H}\binom{H}{z}\pi^z(1-\pi)^{H-z}\frac{1}{F+z+1}, \qquad \pi = \frac{1}{2(1-\varepsilon_{\text{FN}})}. \tag{A60}$$

By the composition property of independent binomial thinning, the auxiliary success count conditional on the true half-sib count follows $\text{Binomial}(H_{\text{true}}, s\pi) = \text{Binomial}(H_{\text{true}}, 1/2)$. Consequently, the corrected estimator satisfies

$$E\left[\widehat{N}_{\text{eff,RB}}^{(\text{FN})} \mid H_{\text{true}}, F\right] = \widehat{N}_{\text{eff,RB}}(H_{\text{true}}, F). \tag{A61}$$

Thus, the corrected estimator has the same unconditional expectation as the original RB estimator under perfect classification. Under the independent-pair multinomial model, its exact relative bias is therefore

$$\text{RBias}\left(\widehat{N}_{\text{eff,RB}}^{(\text{FN})}\right) = -\left(1 - \frac{E[K]}{2M}\right)^{M+1}. \tag{A62}$$

This identity does not imply that the corrected estimator is unbiased or that its sampling variance is unchanged. By the law of total variance,

$$\text{Var}\left(\widehat{N}_{\text{eff,RB}}^{(\text{FN})}\right) = \text{Var}\left(\widehat{N}_{\text{eff,RB}}\right) + E\left[\text{Var}\left\{\widehat{N}_{\text{eff,RB}}^{(\text{FN})} \mid H_{\text{true}}, F\right\}\right]. \tag{A63}$$

The additional term is nonnegative, indicating that correction preserves the expected estimate but does not recover the information lost through imperfect detection.

When false-positive classifications are also present, the corrected auxiliary success probability per pair becomes $p_{\text{obs}} = Q_{\text{FS}} + Q_{\text{HS}}/2 + \varepsilon_{\text{FP}}Q_{\text{U}}/(2s)$, instead of the target probability $p = Q_{\text{FS}} + Q_{\text{HS}}/2$. Under independent pair comparisons, the resulting relative bias is

$$\text{RBias}_{\text{FN,FP}} = \frac{p}{p_{\text{obs}}}\left[1 - (1 - p_{\text{obs}})^{M+1}\right] - 1. \tag{A64}$$

We evaluated the corrected estimator using the same nine misclassification scenarios described in Appendix S4.3, comparing its relative bias and relative RMSE with those of the uncorrected estimator (Fig. 3 in the main text). The correction assumes that the half-sib false-negative probability is known. Uncertainty in this probability, errors involving full-sib classifications, and confidence interval recalibration were not considered.

Table S1: Finite-sample performance under the multinomial pair model across 48 parameter combinations. Relative bias, relative RMSE, and coverage are expressed as percentages.

| Scenario | | RB estimator | | Moment estimator[a] | | Infinite | 95% CI | No observed full-sib pairs | | |
|---|---|---|---|---|---|---|---|---|---|---|
| $E[K]$ | $r_{\mathrm{FS}}$ | Bias (%) | RRMSE (%) | Bias (%) | RRMSE (%) | $P(K=0)$ | Coverage (%) | $n_{F=0}$ | $C_{F=0}$ (%) | $C_{F=0,H>0}$ (%) |
| 0.5 | 0 | -77.9 | 78.0 | -56.1 | 57.2 | 0.6095 | 98.5 | 100000 | 98.5 | 96.2 |
| 1 | 0 | -60.6 | 61.4 | -23.3 | 36.5 | 0.3679 | 98.1 | 100000 | 98.1 | 96.9 |
| 2 | 0 | -36.7 | 41.6 | 15.6 | 62.3 | 0.1349 | 98.3 | 100000 | 98.3 | 98.1 |
| 3 | 0 | -22.5 | 35.3 | 29.4 | 85.9 | 0.0495 | 98.8 | 100000 | 98.8 | 98.8 |
| 5 | 0 | -8.4 | 35.7 | 28.4 | 91.3 | 0.0065 | 98.6 | 100000 | 98.6 | 98.6 |
| 8 | 0 | -2.0 | 35.4 | 17.2 | 66.3 | 0.0003 | 96.9 | 100000 | 96.9 | 96.9 |
| 12 | 0 | -0.3 | 30.8 | 10.2 | 42.0 | 0.0000 | 95.9 | 100000 | 95.9 | 95.9 |
| 20 | 0 | 0.1 | 23.6 | 5.7 | 27.3 | 0.0000 | 95.7 | 100000 | 95.7 | 95.7 |
| 0.5 | 0.1 | -77.9 | 78.0 | -56.9 | 58.1 | 0.6195 | 98.8 | 97557 | 98.9 | 97.1 |
| 1 | 0.1 | -60.6 | 61.4 | -24.4 | 37.7 | 0.3896 | 98.4 | 95143 | 98.7 | 97.8 |
| 2 | 0.1 | -36.8 | 42.2 | 14.9 | 62.7 | 0.1494 | 98.6 | 90494 | 99.0 | 98.7 |
| 3 | 0.1 | -22.3 | 36.4 | 31.1 | 88.4 | 0.0573 | 98.5 | 85891 | 99.3 | 99.3 |
| 5 | 0.1 | -8.2 | 37.8 | 31.5 | 97.1 | 0.0086 | 98.4 | 77824 | 99.4 | 99.4 |
| 8 | 0.1 | -1.9 | 37.8 | 19.4 | 72.2 | 0.0006 | 96.4 | 67001 | 96.7 | 96.8 |
| 12 | 0.1 | -0.3 | 33.0 | 11.5 | 47.2 | 0.0000 | 95.9 | 54961 | 94.9 | 94.9 |
| 20 | 0.1 | 0.1 | 24.9 | 6.3 | 29.1 | 0.0000 | 96.0 | 36943 | 93.8 | 93.8 |
| 0.5 | 0.25 | -77.9 | 78.0 | -58.6 | 60.0 | 0.6484 | 99.0 | 94020 | 99.3 | 97.7 |
| 1 | 0.25 | -60.6 | 61.5 | -26.8 | 39.8 | 0.4192 | 98.7 | 88200 | 99.3 | 98.6 |
| 2 | 0.25 | -36.8 | 43.0 | 13.9 | 63.2 | 0.1722 | 98.8 | 77867 | 99.6 | 99.5 |
| 3 | 0.25 | -22.4 | 38.2 | 31.9 | 90.8 | 0.0713 | 98.5 | 68623 | 99.8 | 99.7 |
| 5 | 0.25 | -8.3 | 40.7 | 35.0 | 104.2 | 0.0125 | 98.5 | 53407 | 99.9 | 99.9 |
| 8 | 0.25 | -1.8 | 41.0 | 23.0 | 82.2 | 0.0010 | 96.1 | 36781 | 93.7 | 94.0 |
| 12 | 0.25 | 0.0 | 35.8 | 13.7 | 53.5 | 0.0000 | 95.5 | 22618 | 88.0 | 88.0 |
| 20 | 0.25 | -0.1 | 26.7 | 7.1 | 31.7 | 0.0000 | 96.0 | 8077 | 81.5 | 81.5 |
| 0.5 | 0.5 | -77.9 | 78.0 | -62.4 | 63.9 | 0.6850 | 99.3 | 88090 | 99.8 | 99.0 |
| 1 | 0.5 | -60.6 | 61.7 | -32.2 | 44.0 | 0.4765 | 99.1 | 78041 | 99.8 | 99.5 |
| 2 | 0.5 | -36.7 | 44.2 | 9.2 | 62.2 | 0.2239 | 98.7 | 60734 | 99.9 | 99.9 |
| 3 | 0.5 | -22.4 | 41.2 | 30.1 | 91.0 | 0.1056 | 98.6 | 47116 | 100.0 | 100.0 |
| 5 | 0.5 | -8.2 | 45.6 | 39.6 | 114.2 | 0.0237 | 98.7 | 28455 | 100.0 | 100.0 |
| 8 | 0.5 | -1.8 | 46.2 | 29.3 | 99.9 | 0.0023 | 95.2 | 13623 | 75.9 | 77.3 |
| 12 | 0.5 | -0.2 | 40.6 | 17.4 | 68.5 | 0.0001 | 95.8 | 5071 | 54.8 | 55.0 |
| 20 | 0.5 | 0.0 | 29.9 | 8.9 | 37.2 | 0.0000 | 96.0 | 633 | 33.3 | 33.3 |
| 0.5 | 0.75 | -77.9 | 78.1 | -67.9 | 69.2 | 0.7308 | 99.6 | 82800 | 100.0 | 99.8 |
| 1 | 0.75 | -60.6 | 61.9 | -41.0 | 49.5 | 0.5357 | 99.2 | 68836 | 100.0 | 99.9 |
| 2 | 0.75 | -36.9 | 45.7 | -1.8 | 56.2 | 0.2840 | 98.8 | 47135 | 100.0 | 100.0 |
| 3 | 0.75 | -22.4 | 44.3 | 21.4 | 82.7 | 0.1542 | 98.6 | 32240 | 100.0 | 100.0 |
| 5 | 0.75 | -8.3 | 50.6 | 38.9 | 114.1 | 0.0442 | 98.6 | 15348 | 100.0 | 100.0 |
| 8 | 0.75 | -1.6 | 52.1 | 34.7 | 113.3 | 0.0069 | 95.1 | 5035 | 31.2 | 36.2 |
| 12 | 0.75 | -0.1 | 44.9 | 22.0 | 83.4 | 0.0005 | 96.4 | 1144 | 8.9 | 9.3 |
| 20 | 0.75 | 0.1 | 33.0 | 10.9 | 44.6 | 0.0000 | 96.2 | 51 | 0.0 | 0.0 |
| 0.5 | 1 | -77.9 | 78.1 | -76.6 | 76.7 | 0.7791 | 99.8 | 77905 | 100.0 | – |
| 1 | 1 | -60.7 | 62.1 | -56.1 | 57.3 | 0.6065 | 98.5 | 60652 | 100.0 | – |
| 2 | 1 | -36.8 | 47.0 | -23.4 | 36.6 | 0.3682 | 98.1 | 36824 | 100.0 | – |

*Continued on next page*

*Table S1 (continued)*

| Scenario | | RB estimator | | Moment estimator[a] | | Infinite | 95% CI | No observed full-sib pairs | | |
|---|---|---|---|---|---|---|---|---|---|---|
| $E[K]$ | $r_{\mathrm{FS}}$ | Bias (%) | RRMSE (%) | Bias (%) | RRMSE (%) | $P(K=0)$ | Coverage (%) | $n_{F=0}$ | $C_{F=0}$ (%) | $C_{F=0,H>0}$ (%) |
| 3 | 1 | -22.2 | 47.1 | 0.0 | 45.2 | 0.2235 | 98.2 | 22353 | 100.0 | – |
| 5 | 1 | -8.1 | 55.7 | 24.8 | 76.3 | 0.0827 | 98.6 | 8272 | 100.0 | – |
| 8 | 1 | -1.7 | 57.6 | 32.2 | 94.7 | 0.0183 | 96.1 | 1832 | 0.0 | – |
| 12 | 1 | -0.5 | 49.5 | 24.3 | 83.8 | 0.0024 | 96.3 | 240 | 0.0 | – |
| 20 | 1 | 0.1 | 36.6 | 13.1 | 52.7 | 0.0001 | 97.4 | 7 | 0.0 | – |

*Notes.* Each scenario used $n = 200$ offspring ($M = 19{,}900$ pairwise comparisons) and 100,000 replicates. RB: Rao–Blackwellized estimator; RRMSE: relative root mean squared error. $r_{\mathrm{FS}}$ is the proportion of expected weighted kin count contributed by full-sib pairs. $n_{F=0}$ is the number of replicates with no full-sib pairs; $C_{F=0}$ and $C_{F=0,H>0}$ are empirical 95% CI coverage conditional on $F = 0$ and $F = 0, H > 0$, respectively. [a]Moment bias and RRMSE are conditional on $K > 0$; RB metrics and overall CI coverage include all replicates. – indicates an undefined conditional coverage.

Table S2: Finite-sample performance under the individual-based reproductive model across 96 parameter combinations. Each scenario comprises 10,000 independent replicates. Relative bias, relative RMSE, and coverage are expressed as percentages.

| Simulation scenario | | | | Dispersion | RB estimator | | Moment estimator[a] | | Zero kin | 95% CI coverage | |
|---|---|---|---|---|---|---|---|---|---|---|---|
| $n$ | $N^*_{\text{eff}}$ | $\rho$ | $E[K]$ | Observed VMR | Bias (%) | RRMSE (%) | Bias (%) | RRMSE (%) | $P(K = 0)$ | Overall (%) | $F = 0$ (%) |
| 100 | 4,000 | 0.005 | 4.95 | 1.12 | -7.4 | 37.0 | 31.6 | 96.4 | 0.009 | 98.0 | 98.0 |
| 100 | 4,000 | 0.01 | 4.95 | 1.10 | -7.5 | 36.7 | 30.8 | 94.3 | 0.009 | 98.0 | 98.0 |
| 100 | 4,000 | 0.02 | 4.95 | 1.09 | -7.6 | 36.6 | 31.0 | 95.1 | 0.008 | 98.1 | 98.1 |
| 100 | 4,000 | 0.05 | 4.95 | 1.09 | -7.9 | 36.1 | 30.1 | 92.6 | 0.007 | 98.1 | 98.1 |
| 100 | 4,000 | 0.2 | 4.95 | 1.09 | -8.0 | 36.4 | 30.2 | 94.2 | 0.008 | 98.1 | 98.1 |
| 100 | 4,000 | 1 | 4.95 | 0.98 | -8.5 | 35.3 | 28.9 | 91.3 | 0.006 | 98.8 | 98.8 |
| 100 | 16,000 | 0.005 | 1.24 | 1.02 | -53.9 | 55.2 | -11.5 | 38.2 | 0.290 | 99.0 | 99.0 |
| 100 | 16,000 | 0.01 | 1.24 | 1.03 | -53.9 | 55.2 | -11.0 | 38.2 | 0.289 | 98.9 | 98.9 |
| 100 | 16,000 | 0.02 | 1.24 | 1.03 | -53.8 | 55.1 | -11.2 | 38.1 | 0.291 | 98.9 | 98.9 |
| 100 | 16,000 | 0.05 | 1.24 | 1.01 | -53.8 | 55.1 | -11.0 | 38.0 | 0.292 | 99.1 | 99.1 |
| 100 | 16,000 | 0.2 | 1.24 | 1.04 | -53.7 | 55.0 | -11.0 | 38.1 | 0.295 | 98.9 | 98.9 |
| 100 | 16,000 | 1 | 1.24 | 1.00 | -53.8 | 55.0 | -10.2 | 37.7 | 0.288 | 99.1 | 99.1 |
| 100 | 64,000 | 0.005 | 0.31 | 1.03 | -85.7 | 85.7 | -71.5 | 71.8 | 0.734 | 99.5 | 99.5 |
| 100 | 64,000 | 0.01 | 0.31 | 1.01 | -85.7 | 85.7 | -71.4 | 71.6 | 0.733 | 99.6 | 99.6 |
| 100 | 64,000 | 0.02 | 0.31 | 0.98 | -85.7 | 85.7 | -71.2 | 71.5 | 0.727 | 99.6 | 99.6 |
| 100 | 64,000 | 0.05 | 0.31 | 1.02 | -85.7 | 85.7 | -71.5 | 71.8 | 0.728 | 99.5 | 99.5 |
| 100 | 64,000 | 0.2 | 0.31 | 1.00 | -85.7 | 85.7 | -71.4 | 71.6 | 0.731 | 99.6 | 99.6 |
| 100 | 64,000 | 1 | 0.31 | 1.00 | -85.7 | 85.7 | -71.4 | 71.7 | 0.732 | 99.6 | 99.6 |
| 100 | 256,000 | 0.005 | 0.08 | 1.01 | -96.2 | 96.2 | -92.4 | 92.4 | 0.927 | 99.7 | 99.7 |
| 100 | 256,000 | 0.01 | 0.08 | 0.99 | -96.2 | 96.2 | -92.4 | 92.4 | 0.926 | 99.8 | 99.8 |
| 100 | 256,000 | 0.02 | 0.08 | 1.00 | -96.2 | 96.2 | -92.4 | 92.4 | 0.924 | 99.7 | 99.7 |
| 100 | 256,000 | 0.05 | 0.08 | 1.00 | -96.2 | 96.2 | -92.4 | 92.4 | 0.927 | 99.7 | 99.7 |
| 100 | 256,000 | 0.2 | 0.08 | 1.00 | -96.2 | 96.2 | -92.4 | 92.4 | 0.928 | 99.7 | 99.7 |
| 100 | 256,000 | 1 | 0.08 | 0.98 | -96.2 | 96.2 | -92.4 | 92.4 | 0.926 | 99.8 | 99.8 |
| 200 | 4,000 | 0.005 | 19.90 | 1.21 | 1.1 | 26.1 | 6.9 | 30.4 | 0.000 | 93.5 | 93.5 |
| 200 | 4,000 | 0.01 | 19.90 | 1.18 | 1.2 | 25.5 | 7.0 | 29.7 | 0.000 | 93.8 | 93.9 |
| 200 | 4,000 | 0.02 | 19.90 | 1.21 | 1.4 | 26.3 | 7.3 | 30.7 | 0.000 | 93.7 | 93.7 |
| 200 | 4,000 | 0.05 | 19.90 | 1.17 | 1.0 | 25.9 | 6.8 | 30.2 | 0.000 | 94.1 | 94.1 |
| 200 | 4,000 | 0.2 | 19.90 | 1.17 | 0.9 | 25.6 | 6.6 | 29.9 | 0.000 | 94.1 | 94.1 |
| 200 | 4,000 | 1 | 19.90 | 0.98 | -0.1 | 23.4 | 5.5 | 27.1 | 0.000 | 95.7 | 95.8 |
| 200 | 16,000 | 0.005 | 4.97 | 1.09 | -7.4 | 36.5 | 31.2 | 94.8 | 0.008 | 98.1 | 98.1 |
| 200 | 16,000 | 0.01 | 4.97 | 1.06 | -7.9 | 36.7 | 30.8 | 96.6 | 0.007 | 98.1 | 98.1 |
| 200 | 16,000 | 0.02 | 4.97 | 1.04 | -8.3 | 36.3 | 29.4 | 93.5 | 0.007 | 98.4 | 98.4 |
| 200 | 16,000 | 0.05 | 4.97 | 1.05 | -7.9 | 36.2 | 29.6 | 92.8 | 0.008 | 98.2 | 98.2 |
| 200 | 16,000 | 0.2 | 4.97 | 1.01 | -7.9 | 35.5 | 29.3 | 90.7 | 0.007 | 98.5 | 98.5 |
| 200 | 16,000 | 1 | 4.97 | 0.99 | -8.4 | 35.7 | 27.9 | 89.9 | 0.008 | 98.6 | 98.6 |
| 200 | 64,000 | 0.005 | 1.24 | 1.00 | -53.8 | 55.1 | -10.6 | 38.1 | 0.280 | 98.9 | 98.9 |
| 200 | 64,000 | 0.01 | 1.24 | 1.03 | -53.6 | 54.9 | -11.0 | 38.3 | 0.293 | 98.9 | 98.9 |
| 200 | 64,000 | 0.02 | 1.24 | 1.02 | -53.6 | 54.9 | -10.2 | 38.1 | 0.288 | 99.0 | 99.0 |
| 200 | 64,000 | 0.05 | 1.24 | 1.02 | -53.5 | 54.8 | -10.6 | 38.1 | 0.296 | 99.0 | 99.0 |
| 200 | 64,000 | 0.2 | 1.24 | 1.00 | -53.9 | 55.2 | -10.8 | 38.2 | 0.280 | 99.1 | 99.1 |
| 200 | 64,000 | 1 | 1.24 | 0.99 | -53.8 | 55.2 | -11.3 | 38.3 | 0.284 | 99.2 | 99.2 |

*Continued on next page*

*Table S2 (continued)*

| Simulation scenario | | | | Dispersion | RB estimator | | Moment estimator[a] | | Zero kin | 95% CI coverage | |
|---|---|---|---|---|---|---|---|---|---|---|---|
| $n$ | $N^*_{\text{eff}}$ | $\rho$ | $E[K]$ | Observed VMR | Bias (%) | RRMSE (%) | Bias (%) | RRMSE (%) | $P(K=0)$ | Overall (%) | $F=0$ (%) |
| 200 | 256,000 | 0.005 | 0.31 | 1.02 | -85.6 | 85.6 | -71.4 | 71.7 | 0.733 | 99.5 | 99.5 |
| 200 | 256,000 | 0.01 | 0.31 | 1.02 | -85.6 | 85.6 | -71.5 | 71.8 | 0.736 | 99.6 | 99.6 |
| 200 | 256,000 | 0.02 | 0.31 | 1.00 | -85.6 | 85.6 | -71.3 | 71.5 | 0.736 | 99.6 | 99.6 |
| 200 | 256,000 | 0.05 | 0.31 | 0.99 | -85.6 | 85.6 | -71.2 | 71.4 | 0.732 | 99.7 | 99.7 |
| 200 | 256,000 | 0.2 | 0.31 | 1.00 | -85.6 | 85.7 | -71.4 | 71.6 | 0.727 | 99.6 | 99.6 |
| 200 | 256,000 | 1 | 0.31 | 1.01 | -85.6 | 85.7 | -71.2 | 71.4 | 0.725 | 99.4 | 99.4 |
| 400 | 4,000 | 0.005 | 79.80 | 1.43 | 0.4 | 13.5 | 1.7 | 13.9 | 0.000 | 90.9 | 91.0 |
| 400 | 4,000 | 0.01 | 79.80 | 1.44 | 0.5 | 13.7 | 1.8 | 14.2 | 0.000 | 90.8 | 90.9 |
| 400 | 4,000 | 0.02 | 79.80 | 1.41 | 0.3 | 13.5 | 1.6 | 13.9 | 0.000 | 91.2 | 91.2 |
| 400 | 4,000 | 0.05 | 79.80 | 1.45 | 0.4 | 13.7 | 1.7 | 14.1 | 0.000 | 90.7 | 90.7 |
| 400 | 4,000 | 0.2 | 79.80 | 1.35 | 0.4 | 13.1 | 1.7 | 13.5 | 0.000 | 92.0 | 92.1 |
| 400 | 4,000 | 1 | 79.80 | 1.00 | 0.0 | 11.3 | 1.3 | 11.7 | 0.000 | 95.5 | 95.6 |
| 400 | 16,000 | 0.005 | 19.95 | 1.10 | 0.1 | 24.4 | 5.8 | 28.1 | 0.000 | 94.8 | 94.8 |
| 400 | 16,000 | 0.01 | 19.95 | 1.07 | 0.3 | 24.1 | 6.0 | 27.8 | 0.000 | 95.0 | 95.0 |
| 400 | 16,000 | 0.02 | 19.95 | 1.12 | 0.9 | 25.1 | 6.6 | 29.1 | 0.000 | 94.5 | 94.4 |
| 400 | 16,000 | 0.05 | 19.95 | 1.10 | 0.1 | 24.7 | 5.7 | 28.5 | 0.000 | 94.7 | 94.7 |
| 400 | 16,000 | 0.2 | 19.95 | 1.05 | 0.1 | 24.0 | 5.7 | 27.7 | 0.000 | 95.1 | 95.1 |
| 400 | 16,000 | 1 | 19.95 | 1.02 | 0.2 | 24.1 | 5.9 | 28.0 | 0.000 | 95.7 | 95.7 |
| 400 | 64,000 | 0.005 | 4.99 | 1.04 | -7.5 | 36.7 | 30.1 | 93.6 | 0.009 | 98.5 | 98.5 |
| 400 | 64,000 | 0.01 | 4.99 | 1.01 | -8.0 | 35.8 | 29.2 | 91.5 | 0.007 | 98.6 | 98.6 |
| 400 | 64,000 | 0.02 | 4.99 | 1.02 | -7.9 | 36.3 | 29.4 | 92.6 | 0.008 | 98.6 | 98.6 |
| 400 | 64,000 | 0.05 | 4.99 | 1.03 | -8.2 | 36.2 | 28.5 | 91.3 | 0.008 | 98.4 | 98.4 |
| 400 | 64,000 | 0.2 | 4.99 | 1.00 | -8.2 | 35.6 | 29.4 | 92.8 | 0.006 | 98.7 | 98.7 |
| 400 | 64,000 | 1 | 4.99 | 0.97 | -8.3 | 35.4 | 28.8 | 91.3 | 0.006 | 98.8 | 98.8 |
| 400 | 256,000 | 0.005 | 1.25 | 1.02 | -53.6 | 54.9 | -10.1 | 38.2 | 0.286 | 99.0 | 99.0 |
| 400 | 256,000 | 0.01 | 1.25 | 1.00 | -53.6 | 55.0 | -11.2 | 38.4 | 0.288 | 99.1 | 99.1 |
| 400 | 256,000 | 0.02 | 1.25 | 1.01 | -53.6 | 54.9 | -10.9 | 38.3 | 0.290 | 99.0 | 99.0 |
| 400 | 256,000 | 0.05 | 1.25 | 0.99 | -53.7 | 55.0 | -10.3 | 38.0 | 0.280 | 98.9 | 98.9 |
| 400 | 256,000 | 0.2 | 1.25 | 0.99 | -53.6 | 54.9 | -10.6 | 38.1 | 0.288 | 99.2 | 99.2 |
| 400 | 256,000 | 1 | 1.25 | 0.99 | -53.5 | 54.9 | -10.7 | 38.1 | 0.289 | 99.1 | 99.1 |
| 800 | 4,000 | 0.005 | 319.60 | 1.95 | 0.3 | 7.8 | 0.6 | 7.9 | 0.000 | 84.6 | 84.7 |
| 800 | 4,000 | 0.01 | 319.60 | 1.93 | 0.4 | 7.8 | 0.7 | 7.9 | 0.000 | 84.9 | 85.0 |
| 800 | 4,000 | 0.02 | 319.60 | 1.96 | 0.2 | 7.8 | 0.6 | 7.9 | 0.000 | 84.6 | 84.6 |
| 800 | 4,000 | 0.05 | 319.60 | 1.95 | 0.3 | 7.8 | 0.6 | 7.9 | 0.000 | 84.9 | 84.9 |
| 800 | 4,000 | 0.2 | 319.60 | 1.70 | 0.3 | 7.3 | 0.6 | 7.4 | 0.000 | 87.0 | 86.9 |
| 800 | 4,000 | 1 | 319.60 | 0.99 | -0.0 | 5.6 | 0.3 | 5.6 | 0.000 | 95.2 | 95.2 |
| 800 | 16,000 | 0.005 | 79.90 | 1.17 | -0.0 | 12.2 | 1.3 | 12.6 | 0.000 | 93.8 | 93.8 |
| 800 | 16,000 | 0.01 | 79.90 | 1.22 | 0.3 | 12.5 | 1.6 | 12.9 | 0.000 | 93.0 | 93.0 |
| 800 | 16,000 | 0.02 | 79.90 | 1.20 | 0.1 | 12.3 | 1.4 | 12.7 | 0.000 | 93.4 | 93.4 |
| 800 | 16,000 | 0.05 | 79.90 | 1.17 | 0.3 | 12.3 | 1.6 | 12.7 | 0.000 | 93.5 | 93.5 |
| 800 | 16,000 | 0.2 | 79.90 | 1.17 | 0.1 | 12.2 | 1.4 | 12.6 | 0.000 | 93.6 | 93.6 |
| 800 | 16,000 | 1 | 79.90 | 1.00 | -0.0 | 11.2 | 1.3 | 11.6 | 0.000 | 95.8 | 95.7 |
| 800 | 64,000 | 0.005 | 19.98 | 1.06 | 0.1 | 24.1 | 5.8 | 27.8 | 0.000 | 95.0 | 95.0 |
| 800 | 64,000 | 0.01 | 19.98 | 1.04 | 0.2 | 24.3 | 5.9 | 28.1 | 0.000 | 95.3 | 95.3 |

*Continued on next page*

*Table S2 (continued)*

| Simulation scenario | | | | Dispersion | RB estimator | | Moment estimator[a] | | Zero kin | 95% CI coverage | |
| --- | --- | --- | --- | --- | --- | --- | --- | --- | --- | --- | --- |
| $n$ | $N^*_{\text{eff}}$ | $\rho$ | $E[K]$ | Observed VMR | Bias (%) | RRMSE (%) | Bias (%) | RRMSE (%) | $P(K = 0)$ | Overall (%) | $F = 0$ (%) |
| 800 | 64,000 | 0.02 | 19.98 | 1.03 | -0.4 | 23.6 | 5.2 | 27.1 | 0.000 | 95.3 | 95.3 |
| 800 | 64,000 | 0.05 | 19.98 | 1.05 | 0.2 | 24.2 | 5.8 | 27.9 | 0.000 | 95.1 | 95.1 |
| 800 | 64,000 | 0.2 | 19.98 | 1.04 | -0.3 | 23.9 | 5.3 | 27.6 | 0.000 | 95.2 | 95.2 |
| 800 | 64,000 | 1 | 19.98 | 0.99 | -0.2 | 23.2 | 5.4 | 26.7 | 0.000 | 95.8 | 95.7 |
| 800 | 256,000 | 0.005 | 4.99 | 1.03 | -8.0 | 35.9 | 29.4 | 91.8 | 0.007 | 98.6 | 98.6 |
| 800 | 256,000 | 0.01 | 4.99 | 1.02 | -8.3 | 35.9 | 29.5 | 93.9 | 0.006 | 98.5 | 98.5 |
| 800 | 256,000 | 0.02 | 4.99 | 1.00 | -8.0 | 35.9 | 29.7 | 93.7 | 0.007 | 98.8 | 98.8 |
| 800 | 256,000 | 0.05 | 4.99 | 1.02 | -7.6 | 36.2 | 30.2 | 93.2 | 0.007 | 98.4 | 98.4 |
| 800 | 256,000 | 0.2 | 4.99 | 0.99 | -8.1 | 35.6 | 28.8 | 91.0 | 0.007 | 98.6 | 98.6 |
| 800 | 256,000 | 1 | 4.99 | 1.00 | -8.2 | 35.7 | 28.3 | 90.1 | 0.007 | 98.5 | 98.5 |

*Notes.* $N^*_{\text{eff}}$ is the target effective size, equal to the marginal effective size used as the reference value; it is not the realized effective size of a particular parental population. $\rho$ denotes the target ratio of effective size to total breeder abundance. $E[K]$ is the nominal expected weighted kin count. VMR is the empirical variance-to-mean ratio of $K$ across replicates. RB: Rao–Blackwellized estimator; RRMSE: relative root mean squared error. $P(K = 0)$ is also the probability of an infinite conventional moment estimate. Overall and $F = 0$ coverage refer to the proposed nominal 95% confidence interval, evaluated across all replicates or conditional on no observed full-sib pairs, respectively. [a]Moment bias and RRMSE are calculated only for replicates with $K > 0$; RB bias and RRMSE are calculated over all replicates. All values were computed from 10,000 replicates per scenario.

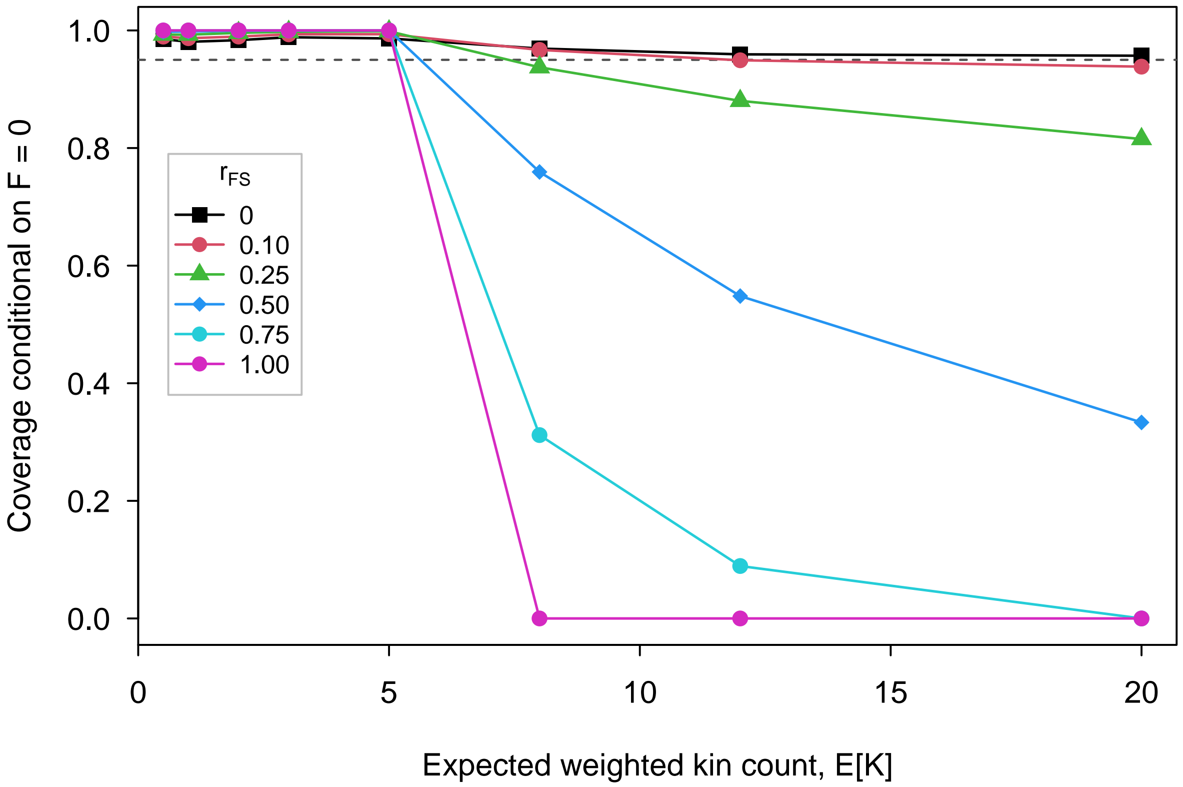


Figure S1: Empirical 95% confidence interval coverage conditional on observing no full-sib pairs ($F = 0$) under the multinomial pair model. The full-sib contribution ratio $r_{\mathrm{FS}}$ was varied independently across six levels. The dashed horizontal line indicates the nominal 95% coverage probability.
